# *Pyrenophora teres* f. *teres* deploys the effector vRpt5 to defeat *Rpt5*-mediated resistance in barley

**DOI:** 10.64898/2026.12.16.774540

**Authors:** Michele C. Malvestiti, Ashley C. Nelson, Ryan M. Skiba, Jana Sperschneider, Pawel Borowicz, Zhaohui Liu, Robert S. Brueggeman, Timothy L. Friesen

**Affiliations:** Department of Plant Pathology, Microbiology, and Biotechnology North Dakota State University, Fargo, ND, USA; Cereals Crops Improvement Research Unit, USDA-ARS, Fargo, ND, USA; CSIRO Agriculture and Food, Canberra, Australian Capital Territory, Australia; Department of Animal Science, North Dakota State University, Fargo, North Dakota, 58102, USA; Department of Crop and Soil Sciences, Washington State University, Pullman, WA, USA

**Keywords:** Barley, effector biology, necrotrophic fungal pathogen, net form net blotch, resistance, virulence

## Abstract

Net form net blotch, caused by the fungal pathogen *Pyrenophora teres* f. *teres*, threatens global barley production. The widely used resistance gene *Rpt5* has been overcome by virulent isolates. We sought to identify and functionally validate the effector overcoming *Rpt5*-mediated resistance.

QTL and GWAS mapping narrowed a virulence region on Chr1 to a 6 kb interval. RNAseq and effector-prediction pipelines identified the effector gene *vRpt5*. Functional validation employed CRISPR–Cas9-mediated gene disruption, complementation, and gain-of-function mutants, followed by disease assays and peptide infiltrations on *Rpt5*-resistant barley. Host population QTL analysis evaluated genetic interactions, while expression profiling and confocal microscopy characterized *vRpt5* during infection.

The knottin-like effector vRpt5 confers virulence on *Rpt5*-resistant barley. *vRpt5* disruption reduced disease on *Rpt5* lines, whereas complementation restored virulence, and introduction into an avirulent isolate increased virulence. QTL analyses showed that *vRpt5* genetically targets *Rpt5*. Expression peaked during lesion formation. Confocal microscopy and peptide infiltrations confirmed *vRpt5*’s importance in mesophyll colonization.

*vRpt5* is the first validated effector in *P. teres* f. *teres* and is responsible for overcoming *Rpt5*-mediated resistance in barley. *vRpt5* represents a key mechanism of pathogen adaptation to resistance gene deployment, with implications for effector biology and effector-informed breeding.

## Introduction

Barley (*Hordeum vulgare*) is one of the most valuable cereal crops worldwide with a yearly production of 150 million metric tons (FAS-USDA, 2025). Net form net blotch (NFNB) is a globally occurring foliar disease caused by the Ascomycete *Pyrenophora teres* f. *teres* (reviewed in Liu *et al*., 2011; Clare *et al*., 2020). Among the different pests and diseases affecting barley, NFNB is often the most destructive, with yearly losses up to 30% (GRDC, 2025). NFNB initially appears as brown dot-like lesions. On susceptible barley genotypes, these lesions expand into longitudinal and transverse dark-brown striations of necrotic tissue, forming a net-like pattern (Liu *et al*., 2011; Clare *et al*., 2020).

As a necrotrophic pathogen, *P. teres* f. *teres* uses secreted effector proteins to manipulate host immunity for successful infection and disease development (Liu *et al*., 2011, 2015; Clare *et al*., 2020). As shown in other interactions between plants and necrotrophic fungal pathogens, effectors often act in an inverse gene-for-gene manner (Friesen *et al*. 2007; Oliver & Solomon, 2010; Oliver *et al*., 2012; Faris & Friesen, 2020; Friesen & Faris, 2021; Kariyawasam *et al*., 2023). Effectors directly or indirectly target host dominant susceptibility genes to activate programmed cell death (PCD), leading to plant susceptibility and allowing colonization of the host (Lorang *et al*., 2007, 2012; Liu *et al*., 2009; Faris *et al*., 2010; Shi *et al*., 2016; Richards *et al*., 2022; Kariyawasam *et al*., 2022). Dominant resistance genes have also been identified in the barley-*P. teres* f. *teres* pathosystem, indicating that a classical gene-for-gene interaction could also be present (Clare *et al*., 2020). Several studies have mapped both dominant NFNB resistance and dominant susceptibility to a genomic region located on barley chromosome (Chr) 6H, indicating the presence of multiple genes or alleles that confer resistance or susceptibility to *P. teres* f. *teres* (Clare *et al*., 2020).

The dominant <u>r</u>esistance to *<u>P</u>yrenophora teres 5* (*Rpt5*) locus was initially identified on Chr6H in the barley line CIho 9819 (hereafter referred to as CI9819, Manninen *et al*., 2000, 2006). *Rpt5* conferred resistance to geographically diverse *P. teres* f. *teres* isolates, where inoculated leaves exhibited an almost immune phenotype with pinpoint, non-expanding necrotic lesions (Khan & Boyd 1969; Manninen *et al*., 2000, 2006; Robinson & Jalli, 1996). Later, by crossing the differential barley lines CIho 5791 (hereafter referred to as CI5791) and Tifang, Koladia *et al*. (2017) developed a recombinant inbred line (RIL) population, CI5791×Tifang (hereafter referred to as the CT population), that was evaluated for NFNB resistance using a global collection of *P. teres* f. *teres* isolates. A QTL associated with NFNB resistance contributed by CI5791 was identified and mapped at the *Rpt5* locus on Chr6H (Koladia *et al*., 2017). More recently, Effertz *et al*. (2024) showed that *Rpt5* resistance was conferred by the *<u>R</u>pt5* <u>c</u>andidate <u>g</u>ene 1 (*Rcg1*) allele harbored by CI5791 that encodes a transmembrane receptor-like protein (RLP) with an extracellular leucine-rich repeat recognition domain. The *Rcg1* resistance allele is harbored by additional NFNB resistant barley lines, including CI9819, ND-Genesis and Heartland (Effertz *et al*., 2024). These findings indicated that *Rpt5* confers a broad and highly effective form of NFNB resistance that has been introgressed into many cultivars used for barley production worldwide (Douiyssi *et al*., 1996; Richards *et al*., 2017; Koladia *et al*., 2017; Effertz *et al*., 2024).

Although valuable progress has been made in understanding the genetics of resistance, *P. teres* f. *teres* virulence remains poorly characterized, and no effector genes have been functionally validated.

Significant improvement in the genetic characterization of *P. teres* f. *teres* virulence associated with *Rpt5* was achieved in a study conducted by Richards *et al*. (2024), in which a set of Moroccan *P. teres* f. *teres* isolates was tested on the barley line CI5791 and on the CT population. Moroccan isolates avirulent on CI5791 showed a significant association with *Rpt5* when inoculated on the CT population presented by Koladia *et al*. (2017). Conversely, virulent isolates such as MorSM40-3, lacked this genetic association, indicating they had overcome *Rpt5*-mediated resistance (Richards *et al*., 2024). In addition, it was observed that when the *P. teres* f. *teres* reference isolate 0-1 (avirulent on CI5791, virulent on Tifang) was inoculated on the CT population, a significant association with the *Rpt5* locus was identified (T. L. Friesen 2024, unpublished results).

Subsequently, Li *et al*. (2024) developed and phenotyped a MorSM40-3×0-1 fungal population resulting in the identification of a QTL associated with virulence on CI5791 mapping to *P. teres* f. *teres* Chr1, whereby the allele contributing to virulence came from MorSM40-3. In addition, Li *et al*. (2024) conducted GWAS using phenotyping data obtained from inoculations on CI5791 to identify the same locus harbored within the QTL interval mapping to *P. teres* f. *teres* Chr1, highlighting the importance of this virulence locus (Li *et al*., 2024).

Based on these findings, we hypothesized that isolate MorSM40-3 harbors an effector contributing to the pathogen’s ability to overcome *Rpt5*-mediated resistance, resulting in NFNB disease in CI5791.

In the current study, we used a multi-omics approach to localize, annotate, characterize and functionally validate the effector gene resulting in <u>v</u>irulence on *<u>Rpt5</u>* (*vRpt5*) in *P. teres* f. *teres*. The *vRpt5* contribution to virulence was assessed using effector gene disruption, complementation, and gain-of-function fungal mutants that were evaluated on different barley lines known to harbor *Rpt5*. Moreover, confocal laser scanning microscopy was used to compare host tissue colonization in the presence and absence of *vRpt5*, and infiltration assays with purified peptide were performed to assess the vRpt5 contribution to disease. We describe the identification and characterization of the first effector in *P. teres* f. *teres,* which provides insights into the molecular mechanism of virulence of this barley pathogen and reveal how this specific effector gene drives the evolutionary adaptation to overcome *Rpt5*-mediated resistance.

## Materials and Methods

### Fungal material and disease assays

*P. teres* f. *teres* isolates 0-1 collected from Ontario, Canada (Tekauz 1990), and MorSM40-3 (hereafter referred to as 40-3) collected from Abda, Morocco (Richards *et al*., 2024; Li *et al*., 2024) were used as reference isolates for mapping and annotating the genomic locus on Chr1 associated with virulence/avirulence on the barley line CI5791 (Wyatt *et al*., 2018; Li *et al*., 2024). These isolates were chosen based on their disease reaction on CI5791 with isolate 40-3 being virulent and 0-1 being avirulent on CI5791 (Richards *et al*., 2024; Li *et al*,. 2024).

Preparation of fungal cultures and conidial suspensions, barley inoculation and disease reaction type scoring are described in Supporting Information Method S1.

### Annotation of the candidate effector gene *vRpt5*

The genomic region of the *vRpt5* candidate effector gene was initially identified on the telomeric end of *P. teres* f. *teres* Chr1 in a 197 kb QTL interval (Li *et al*., 2024). To narrow the region of interest, GWAS analysis was conducted on a global population of *P. teres* f. *teres* isolates as described in Li *et al*. (2024) with the following modifications. Sixty-five isolates originating from different geographical areas (Australia, Azerbaijan, Denmark, Germany, Iran, and USA) (Bioproject: PRJNA923641) were added to the global *P. teres* f. *teres* isolate population used in Li *et al*. (2024). Whole-genome Illumina data for the entire natural population was aligned to an updated genome assembly of isolate 40-3 (Bioproject: PRJNA1515179). Phenotypic data were obtained from inoculations on barley line CI5791 (Method S1). A set of SNP markers was developed and used to perform GWAS with a mixed linear model. Significant marker–trait associations with virulence on CI5791 were identified using the Bonferroni threshold and mapped to the updated 40-3 genome (Table S1).

RNAseq reads generated in Li *et al*. (2024) along with EffectorGeneP (Sperschneider *et al*., 2026), and new deep sequencing PacBio RNAseq data of 40-3 grown *in-vitro* (Bioproject PRJNA1515179) were used to annotate candidate effector genes within and directly adjacent to the GWAS interval (Method S2). Candidate genes were evaluated for sequence polymorphism between parental isolates 40-3 and 0-1.

### Functional characterization of the candidate effector gene *vRpt5*

To validate the contribution to fungal virulence of the candidate effector gene *vRpt5* in the presence of *Rpt5*, we generated a set of *P. teres* f. *teres* mutants using polyethylene glycol-mediated protoplast transformation and CRISPR-Cas9 targeted gene editing (Method S3, Liu & Friesen 2012; Jinek *et al*., 2012). Primers are listed in Table S2.

First, *vRpt5* gene disruption mutants (40-3Δ*vRpt5*) were generated in the wild-type 40-3 isolate. These were obtained by deleting the *vRpt5* start codon and the first 38 bp of the predicted signal peptide-(SP-)coding sequence, and by introducing the nourseothricin resistance cassette (*Nat1^R^*; Leisen *et al*., 2020) as the selectable marker (Fig. S1).

Subsequently we designed a genetic construct to clone *vRpt5*, which included 1000 bp of the putative native promoter and the *vRpt5* coding sequence with the 5’ and 3’ UTRs (Dataset S1). The *vRpt5* sequence was obtained from wild-type 40-3 gDNA and cloned into the plasmid pUC19 using the In-Fusion HD Cloning Kit (Takara’s Bio). The recombined pUC19::*vRpt5*^40-3^ was used to obtain the DNA repair template (DRT) to generate *vRpt5* complementation mutants in 40-3Δ*vRpt5* background, and *vRpt5* gain-of-function mutants in wild-type 0-1. In both cases *vRpt5*^40-3^ was (re-) introduced at its native position on Chr1.

*vRpt5* complementation mutants (40-3Δ*vRpt5*::*vRpt5*^40-3^) were generated via co-transformation by replacing *Nat1^R^* with the *vRpt5*^40-3^ construct. At the same time, the Hygromycin B resistance cassette (*hph*; Liu & Friesen, 2012) was introduced as the selectable marker at an intergenic region (IGR) 2.5 kb downstream of the *vRpt5* stop codon (Fig. S2).

An analogous approach was used to generate *vRpt5* gain-of-function mutants in 0-1 (0-1::*vRpt5*^40-3^). Double strand breaks were introduced at the *vRpt5*^0-1^ locus, to allow homologous recombination with the functional *vRpt5*^40-3^ construct, and the *hph* was introduced at the same IGR selected to generate the complementation mutants (Fig. S3).

For each genetic modification, two independent transformants were isolated as single spore isolates, genotyped using the Phire Plant Direct PCR Kit (Thermo Fisher Scientific; Fig. S4), Sanger sequenced, tested for changes in virulence, and used for *vRpt5* functional analysis.

The contribution to virulence of *vRpt5* was assessed by inoculating all mutants, along with the corresponding recipient isolate, on the barley lines CI5791 (*Rpt5*), CI9819 (*Rpt5*), Heartland (*Rpt5*), ND-Genesis (*Rpt5*), and Beecher (*rpt5*) in three independent disease assays (Method S1). Disease reaction disease reaction types on the different lines were scored on a 1 (highly resistant) to 10 (highly susceptible) (Tekauz, 1985) and represented as violin plots and significant differences between isolates were assessed with one-way ANOVA and a Tukey’s HSD using R (version 4.6.0, R Core Team, 2024, Table S3). In addition, all mutants and the wild-type isolates were inoculated in three independent disease assays on the CT population to validate the function of *vRpt5* by presence/absence of the disease association with *Rpt5* through QTL analysis.

### QTL analysis

QTL analyses of the CT population (consisting of 111 recombinant inbred progeny lines) by each *P. teres* f. *teres* wild-type and mutant isolates were performed using the genetic map generated in Koladia *et al*. (2017), and the corresponding average disease reaction type data using Qgene v4.4.0 (Joehanes & Nelson, 2008). QTL analyses were performed using simple interval mapping (SIM, scan interval = 10). Markers were assigned to their genomic positions according to the physical map of the *H. vulgare* “MorexV3” barley genome (Cantalapiedra *et al*., 2015; Mascher *et al*., 2021). To establish critical logarithm of odds (LOD) thresholds at a significance level of α = 0.05, a permutation test of 1,000 iterations was performed once for each *P. teres* f. *teres* isolate. A single LOD threshold was determined as the average value of the results obtained from the permutation tests (Table S4). LOD values were plotted as line graphs using R.

### Expression analysis of *vRpt5*

To determine the predicted coding sequence (CDS), intron splicing sites, and 5’ and 3’ UTRs of the *vRpt5* transcript, we performed Rapid Amplification of cDNA Ends (RACE) PCR using the FirstChoice RLM-RACE Kit (Thermo Fischer Scientific). Total RNA was collected from CI5791 leaves inoculated with wild-type 40-3 at 96 hours post inoculation (hpi) using the RNeasy Plant Mini Kit (Qiagen) and used to generate 5’ RACE and 3’ RACE cDNA. cDNA samples were used to perform nested 5’ and 3’ end PCR using two internal *vRpt5* specific primers in combination with a primer that aligned with the RACE adapter sequence at the 5’ or the 3’ end of the transcript.

Nested PCR amplicons were cloned into pCR4-TOPO using the TOPO™ TA Cloning Kit (Thermo Fischer Scientific) and Sanger sequenced.

Transcriptional activity of *vRpt5* in *P. teres* f. *teres* wild-type and mutant isolates was analyzed during host infection via reverse transcription (RT-) PCR using the susceptible barley line Beecher for all fungal isolates. 500 ng of total RNA was obtained at 96 hpi and used to perform cDNA synthesis using M-MLV reverse transcriptase (Promega).

The expression profile of *vRpt5* was investigated via reverse transcription quantitative real-time PCR (RT-qPCR). RNA samples were obtained at 0, 4, 8, 12, 24, 36, 48, 72, 96, 120, 144 and 168 hpi from CI5791 leaves inoculated with wild-type 40-3. 500 ng of total RNA were used to perform cDNA synthesis from each time point. Using three biological and four technical replicates for each time point, relative expression of *vRpt5* was calculated as 2^-¦¦Cq^ using the CFX Maestro software (Bio-Rad). The *P. teres* f. *teres actin* gene was used as endogenous control for normalization of *vRpt5* transcript levels. Relative expression of *vRpt5* was plotted as a line graph. `¦`Cq were used to evaluate data for variance homogeneity (Levene’s test) and significant difference between time points with one-way ANOVA and a Tukey’s HSD using R (Table S5). Primers are listed in Table S2.

### Repeat-induced point (RIP) mutation analysis

To determine the occurrence of repeat-induced point (RIP) mutations in the Chr1 region containing *vRpt5*, we analyzed a 21 kb genomic window including 10 kb upstream and 10 kb downstream of *vRpt5* in 40-3. The 21 kb window in 40-3 was compared to the syntenic Chr1 region in 0-1. The “Find Repeats” function in Geneious Prime (v. 2025.0.2) was used to identify repetitive and/or duplicated sequences in the selected 21 kb window (minimum repeat length 400 bp, minimum identity 90%). The identified sequences were blasted against the 40-3 and the 0-1 genomes to identify additional copies. The web software “TheRIPper” with default parameters (http://theripper.hawk.rocks, van Wyk *et al*., 2019) was used to calculate RIP composite index and GC content variation in the selected 21 kb window of both isolates (Table S6). Variation in RIP composite index and GC content in both isolates were plotted as line graphs using R.

### Laser confocal microscopy analysis of the infection process

To compare leaf tissue colonization in the presence and absence of *vRpt5*, we inoculated isolates wild-type 40-3, 40-3Δ*vRpt5*#2, wild-type 0-1 and 0-1::*vRpt5*^40-3^#10 on CI5791. Upon inoculation, five secondary leaves were collected at 4, 24, 48, 72, 96 and 120 hpi. Two leaves were kept intact, and a single 3 cm section was cut from the remaining three leaves. Intact leaves were photographed to follow symptom development, whereas leaf sections were used in a confocal image analysis pipeline to investigate tissue colonization at the microscopic level (Nelson *et al*. 2024, Method S4). Six representative images were taken from three biological replicates of the experiment.

### Structural prediction and physicochemical properties of the vRpt5 protein

The predicted amino acid sequence of vRpt5 was obtained from the corresponding nucleotide sequence using the ExPASy Translate Tool (https://web.expasy.org/translate; Artimo *et al*., 2012). The presence of an N-terminal SP was predicted using “SignalP 6.0” (Teufel *et al*., 2022) and putative functional domains were evaluated using “InterProScan” (Jones *et al*., 2014). Amino acid residues were numbered starting from the N-terminal residue of the mature peptide, (corresponding to Arg20 in the full-length protein sequence). Analysis of physicochemical properties and predicted post-translational modification sites of vRpt5 are described in Method S5. The 3D structure of vRpt5 mature peptide was predicted using “AlphaFold3” (Abramson *et al*., 2024) and the resulting model was analyzed using the web software “Mol* Viewer” (https://molstar.org/viewer, Sehnal *et al*., 2021). The vRpt5 model was used to search for structural homologs using the web database “Protein Data Bank” (PDB, Berman *et al*., 2000), “Foldseek” (van Kempen *et al*., 2024) and “DALI” (Holm *et al*., 2023). OpenAI GPT-5.6 Luna (USAi, 2026; accessed June 2026) was used as auxiliary tool to assist with interpretation of the predicted vRpt5 structure.

### vRpt5 heterologous expression and infiltration assays

The yeast *Pichia pastoris* X-33 and the plasmid pGAPZα-A (Invitrogen) were used for heterologous expression of the mature vRpt5 peptide (Method S5). vRpt5 was partially purified from *Pichia* culture filtrate samples by cation-exchange chromatography using an ÄKTA start chromatography system (GE Healthcare; Method S5). To determine whether vRpt5 caused necrosis and/or chlorosis in the host tissue, partially purified vRpt5 was infiltrated into leaves of CI5791 and Heartland at a concentration of 10 ng µL^-1^ in MES buffer (10 mM, pH = 5.5). Leaf responses were evaluated at 5 days post infiltration and imaged using the chlorophyll autofluorescence method with a Chemidoc XRS system (Bio-Rad) (Landeo Villanueva *et al*., 2021). The contribution to disease of vRpt5 was further evaluated in leaves of CI5791 and Heartland, pre-inoculated with wild-type 0-1 (Method S1). Partially purified vRpt5 samples were infiltrated at 24 h after inoculation in MES buffer (10 mM, pH = 5.5) (Method S5). Infiltrations with the denatured effector were performed upon vRpt5 treatment with dithiothreitol (DTT, Thermo Scientific) in KPO_4_ buffer (10 mM, pH = 7.5) (Method S5). Mock infiltrations were conducted with MES buffer (10 mM, pH = 5.5) with DTT (5 mM). After infiltration, inoculated seedlings were incubated in growth chamber and evaluated at 7 dpi. Both types of infiltration assays were performed in three independent experiments.

## Results

### Identification of the *vRpt5* candidate effector gene

To identify the effector gene conferring virulence on CI5791, we analyzed the genomic region underlying the QTL associated with virulence using the newest 40-3 genome assembly (Bioproject: PRJNA1515179). The 197 kb QTL interval identified on the telomeric end of Chr1 by Li *et al*. (2024) was narrowed to a 6 kb region based on the most significant GWAS markers associated with virulence on CI5791 that were positioned within the Chr1 QTL (Fig. 1a and Table S1).

**Fig. 1.**
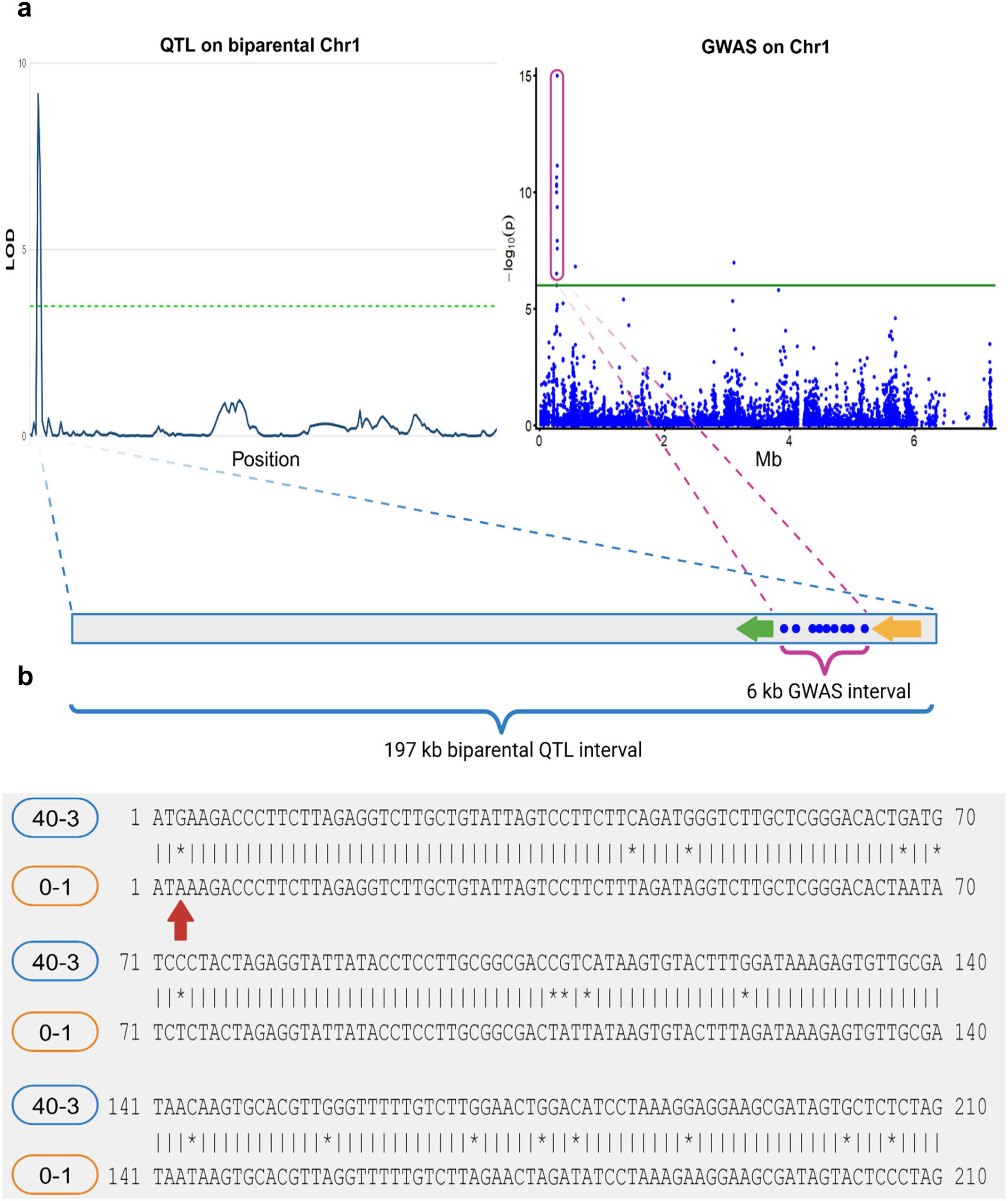
Identification of *vRpt5* in *P. teres* f. *teres* isolate 40-3. (**a**) **Left panel**: Line plot of Chr1 QTL from biparental population 40-3 × 0-1 (Li *et al*. 2024), mapping genetic position (*x*-axis) against LOD value (*y*-axis). A blue bracket on the bottom of the panel highlights the 197 kb QTL interval. **Right panel**: Manhattan plot of GWAS marker-trait associations, mapping physical position (*x*-axis) against -log10 (*P*) (*y*-axis). A pink bracket highlights the 6 kb GWAS interval, featuring significant markers as colored dots. Candidate effector genes are shown as arrows with yellow being Candidate 1, and green being Candidate 2 (*vRpt5*). Green dashed lines on the left panel show the LOD (QTL) thresholds, while the green solid line on the right panel shows the Bonferroni threshold (GWAS). (**b**) Alignment of the Candidate 2 coding sequence in 40-3 and 0-1 showing DNA polymorphisms with the red arrow pointing at the start-codon-lost mutation (ATG→ATA) in 0-1. Created in BioRender. Malvestiti, M. (2026) Fig.1a https://BioRender.com/irgjspc; Fig. 1b https://BioRender.com/a7tgi01.

The 6-kb GWAS interval itself did not contain any predicted effector genes. However, we identified two candidate effector genes positioned immediately adjacent to the GWAS interval, with one located on each flank of the 6-kb interval (Candidate 1 and Candidate 2, Fig. 1a). Candidate 1 showed 93.1% coding-sequence identity between 40-3 (virulent on CI5791) and 0-1 (avirulent on CI5791) with 40-3 harboring a 28 bp insertion, and the 40-3 allele was also present in other CI5791-avirulent isolates and was expressed both during host infection and *in-vitro*. By contrast, Candidate 2 showed 93.2% coding-sequence identity between 0-1 and 40-3, with 0-1 harboring a start codon lost mutation (ATG → ATA) and showing no RNAseq reads, indicating that Candidate 2 in 0-1 was likely nonfunctional (Fig. 1b). Moreover, GWAS data and haplotype alignment showed that the functional allele of Candidate 2 was harbored exclusively by sixteen CI5791-virulent Moroccan isolates (Table S1, Fig. S5), and RNAseq data of 40-3 *in-vitro* fungal culture identified no reads, indicating that Candidate 2 expression might be induced only upon interaction with the host. Based on its virulence-associated distribution, expression pattern, and predicted loss-of-function in 0-1, Candidate 2 was prioritized for functional characterization and designated as *vRpt5*.

### Gene disruption validates virulence function

To verify that *vRpt5* contributed to virulence in the presence of *Rpt5*, we inoculated the *vRpt5* gene disruption mutants (40-3Δ*vRpt5*#2 and 40-3Δ*vRpt5*#5) and the wild-type 40-3 on four barley lines harboring *Rpt5* resistance: CI5791, Heartland, ND-Genesis and CI9819 (Effertz *et al*. 2024), and compared the NFNB symptoms (Fig. 2). At 7 days post inoculation (dpi), leaves inoculated with wild-type 40-3 showed extended net-like necrotic lesions surrounded by chlorosis, with average disease reaction type scoring ranging from 6.00 to 7.33 (Fig. 2, Table S3). By contrast, leaves inoculated with the *vRpt5* disruption mutants developed multiple short striations of necrotic tissue with average disease scores ranging from 2.00 to 3.77 (Fig. 2, Table S3). When the gene disruption mutants were inoculated on the barley line Beecher (*rpt5*), these showed no reduction in virulence compared to 40-3 wild type with average disease scores ranging from 7.00 to 7.94 (Fig. S6, Table S3). These results indicated that gene disruption did not affect general fungal virulence or fitness on a barley line lacking *Rpt5* (Beecher), but the gene disruption mutants showed a substantial reduction in virulence on *Rpt5*-lines.

**Fig. 2.**
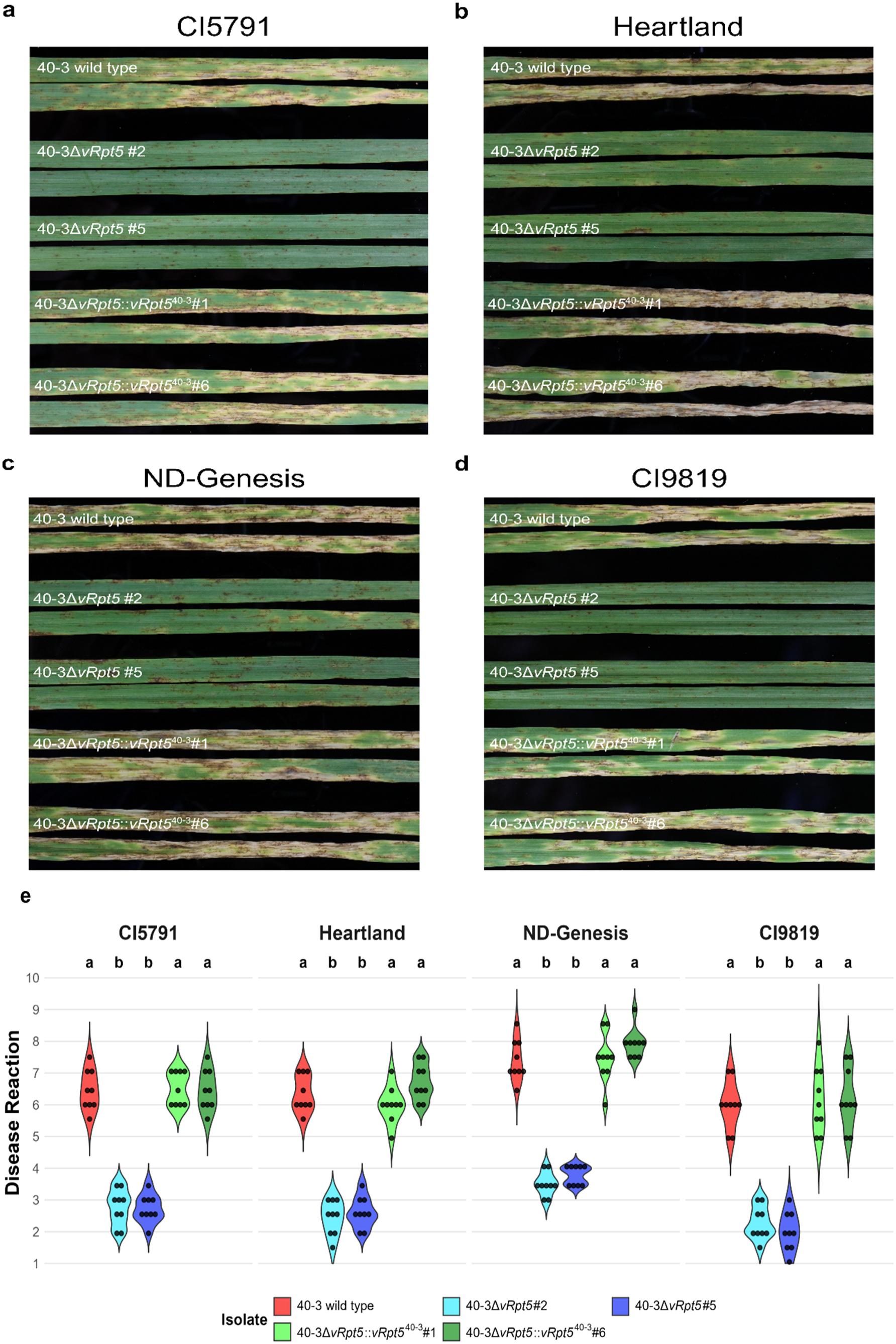
NFNB symptoms observed at 7 dpi on leaves of barley lines. (**a**) CI5791, (**b**) ND-Genesis, (**c**) Heartland, and (**d**) CI9819 upon inoculation with *P. teres* f. *teres* isolate wild-type 40-3 (red), *vRpt5* gene disruption (light blue 40-3Δ*vRpt5*#2, dark blue 40-3Δ*vRpt5*#5), and complementation mutants (light green 40-3Δ*vRpt5*::*vRpt5*^40-3^#1, dark green 40-3Δ*vRpt5*::*vRpt5*^40-3^#6). For each barley line, two representative leaves inoculated with each respective isolate are shown. (**e**) Distribution of disease reaction types scored in three independent disease assays for each isolate-barley combination. Groups with different letters differed significantly at an α = 0.05 using one-way ANOVA and Tukey HSD test. Created in BioRender. Malvestiti, M. (2026) Fig. 2ab https://BioRender.com/8mra8ur; Fig. 2cd https://BioRender.com/2m27wad; Fig. 2e https://BioRender.com/5w2tb8h.

### Gene complementation restores full virulence

To validate that the reduction in virulence observed in the gene disruption mutants was caused by *vRpt5* gene disruption, the complementation mutants (40-3Δ*vRpt5*::*vRpt5*^40-3^#1 and 40-*3*Δ*vRpt5*::*vRpt5*^40-3^#6) were generated by reintroducing the *vRpt5*^40-3^ allele at its native position using 40-3Δ*vRpt5*#2 as the recipient isolate. At 7 dpi, leaves of all *Rpt5*-harboring barley lines inoculated with the complementation mutants displayed NFNB symptoms comparable to 40-3 wild type with average disease scores ranging from 6.00 to 7.94 (Fig. 2, Table S3). When the complementation mutants were inoculated on Beecher, these also showed no change in symptom severity compared to 40-3 wild type with average disease scores ranging from 7.38 to 7.55 (Fig. S6, Table S3). These results indicated that the introduction of the *hph* cassette did not affect general fungal virulence and fitness whereas the reinsertion of *vRpt5* at its native position, fully restored virulence on *Rpt5-*lines.

### *vRpt5* introduction confers virulence in the presence of *Rpt5* resistance

To assess whether *vRpt5* could confer virulence to an avirulent isolate in the presence of *Rpt5*, we generated gain–of–function mutants (0-1::*vRpt5*^40-3^#10 and 0-1::*vRpt5*^40-3^#15) by introducing the complete *vRpt5*^40-3^ functional construct into *P. teres* f. *teres* isolate 0-1 at the position syntenic with *vRpt5* in 40-3. At 7 dpi, leaves of all *Rpt5*-lines inoculated with the gain-of-function mutants showed more severe symptoms compared to the recipient isolate 0-1, whereby wild-type 0-1 could cause only dot-like necrotic lesions, with an average disease scoring ranging from 1.00 to 1.72 (Fig. 3, Table S3). Upon inoculation with the gain-of-function mutants, barley lines Heartland and ND-Genesis showed extended necrotic lesions, with average disease scoring ranging from 6.55 to 7.83 (Fig. 3b, Fig. 3c, Table S3). On CI5791 and CI9819, the gain-of-function mutants produced only short necrotic stripes that, in some cases, were surrounded by chlorosis (Fig. 3a, Fig. 3d; Table S3), with an average disease scoring ranging from 2.61 to 2.88. Although these symptoms were not as strong as those on Heartland and ND-Genesis, they were significantly higher than those caused by the avirulent wild-type isolate 0-1 on both CI5791 and CI9819. These results indicated that although the introduction of *vRpt5* in 0-1 conferred higher virulence on all four *Rpt5*-lines, CI5791 and CI9819 may lack susceptibility factors present in Heartland and ND-Genesis, and/or CI5791 and CI9819 may possess additional resistances absent in Heartland and ND-Genesis, that could be epistatically suppressed by *Rpt5*.

**Fig. 3.**
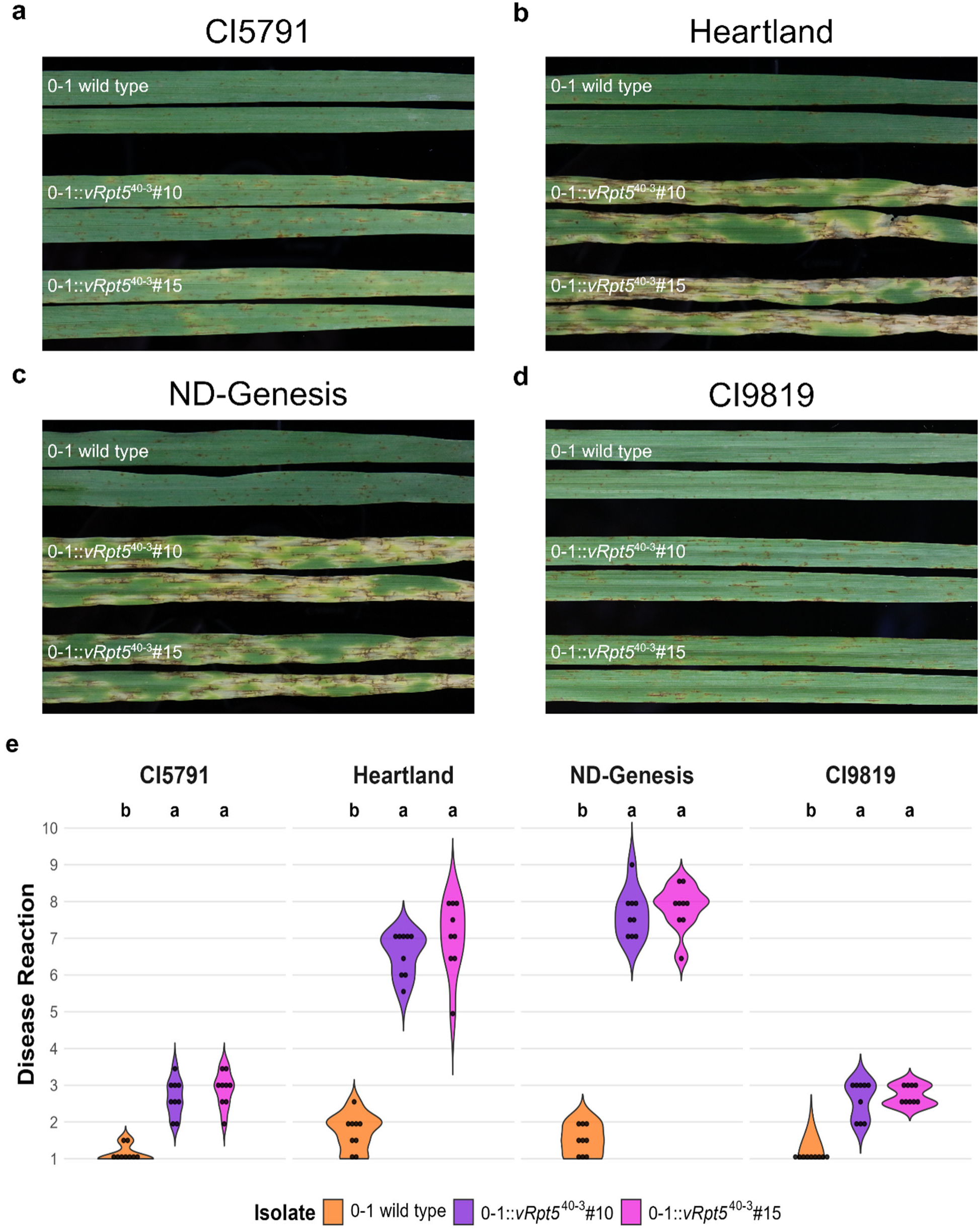
NFNB symptoms observed at 7 dpi on leaves of barley lines. (a) CI5791, (b) ND-Genesis, (c) Heartland, and (d) CI9819 upon inoculation with P. teres f. teres isolate wild-type 0-1 (orange) and vRpt5 gain-of-function mutants (purple 0-1::vRpt540-3#10, pink 0-1::vRpt540-3#15). For each barley line, two representative leaves inoculated with each respective isolate are shown. (e) Distribution of disease reaction types scored in three independent disease assays for each isolate-barley combination. Groups with different letters differed significantly at an α = 0.05 using one-way ANOVA and Tukey HSD test. Created in BioRender. Malvestiti, M. (2026) Fig. 3abcd https://BioRender.com/zfaxjtv; Fig. 3e https://BioRender.com/zmh7swo.

### *vRpt5* associates with the *Rpt5* locus on barley Chr6H

*Rpt5*, the dominant locus conferring broad NFNB resistance, was previously mapped on barley Chr6H using the CI5791 × Tifang (CT) RIL mapping population (Koladia *et al*. 2017). Therefore, this population was used for disease evaluation to determine whether *vRpt5* gene modifications resulted in changes in the association with *Rpt5*. The CT population was inoculated with wild-type 40-3, the *vRpt5* gene disruption (40-3Δ*vRpt5*#2 and 40-3Δ*vRpt5*#5) and complementation mutants (40-3Δ*vRpt5*::*vRpt5*^40-3^#1 and 40-3Δ*vRpt5*::*vRpt5*^40-3^#6). QTL analysis showed that wild-type 40-3 produced no association with *Rpt5* on Chr6H. Instead, 40-3 showed an association with a locus on the long arm of Chr3H. This locus is recognized as *Rpt1* (Bockelman *et al*., 1977) and is linked to resistance contributed by the parental barley line Tifang consistent with previous reports (Fig. 4a, Table 1; Table S4; Koladia *et al*., 2017; Richards *et al*., 2024). When the CT population was inoculated with each of the *vRpt5* disruption mutants, a significant QTL with the resistance allele contributed by CI5791 was identified at the *Rpt5* locus (Fig. 4a, Table 1; Table S4). The *vRpt5* gene disruption mutants also maintained the same association with *Rpt1* on Chr3HL as identified with wild-type 40-3 (Fig. 4a, Table 1; Table S4).

**Fig. 4.**
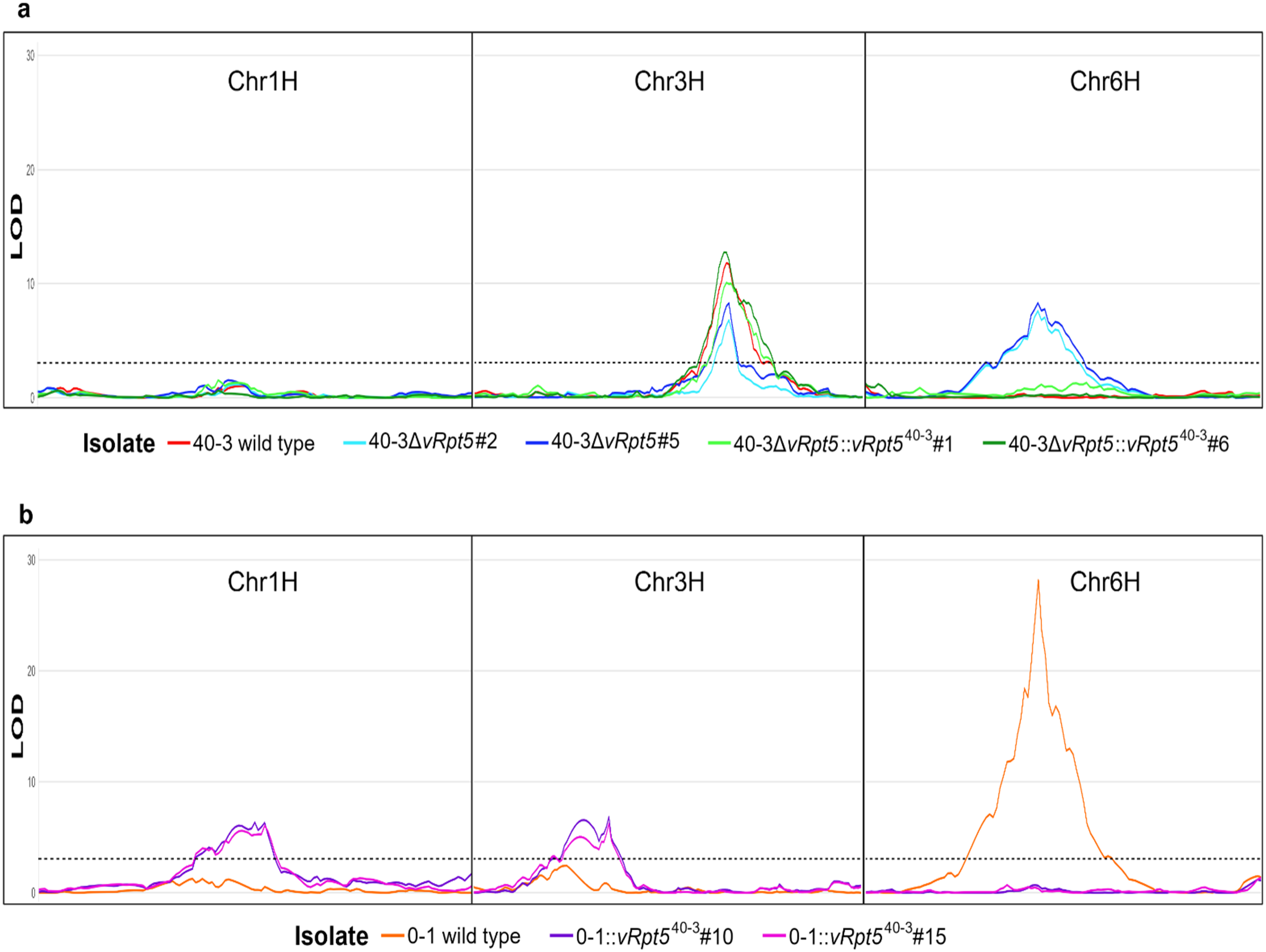
QTL analysis showing significant associations on Chr1H, Chr3H, and Chr6H in the barley population CI5791 × Tifang upon inoculation with (**a**) *P. teres* f. *teres* isolate 40-3 wild-type (red), *vRpt5* gene disruption (light blue 40-3Δ*vRpt5*#2, dark blue 40-3Δ*vRpt5*#5) and complementation mutants (light green 40-3Δ*vRpt5*::*vRpt5*^40-3^#1, dark green 40-3Δ*vRpt5*::*vRpt5*^40-3^#6), and (**b**) with wild-type isolate 0-1 (orange), and *vRpt5* gain-of-function mutants (purple 0-1::*vRpt5*^40-3^#10, and pink 0-1::*vRpt5*^40-3^#15). QTL analysis was performed using simple interval mapping (SIM). The *y*-axis shows the LOD value calculated for a given marker position. The *x*-axis shows the physical position of the markers on the corresponding chromosome. The black dashed line shows the calculated critical LOD threshold (α = 0.05) of 3.052. Created in BioRender. Malvestiti, M. (2026) https://BioRender.com/ffg2cui.

**Table 1.** Explained variance and LOD scores for significant QTL identified in the CI5791 × Tifang population following inoculation with *P. teres* f. *teres* wild-type and mutants isolates. Values are *R*^2^, with LOD scores in parentheses. QTL were considered significant at α = 0.05, with a LOD threshold of 3.052. Significant QTL were identified on Chr1H, Chr3HL distal, Chr3HL proximal and Chr6H, respectively. *R^2^* and LOD values of non-significant (NS) associations are shown in Table S4. For the 0-1 gain-of-function mutants, the QTL identified on Chr3HL mapped to a different genomic position compared to the Chr3HL/*Rpt1* QTL identified upon inoculation with isolate 40-3 wild-type and mutants.

| ***P. teres* f. *teres* isolate** | **Chr1H** | **Chr3HL Distal** | **Chr3HL (*Rpt1*)** | **Chr6H (*Rpt5*)** |
|---|---|---|---|---|
| 40-3 wild-type | NS | NS | 0.35 (10.14) | NS |
| 40-3Δ*vRpt5*#2 | NS | NS | 0.18 (4.96) | 0.24 (6.80) |
| 40-3Δ*vRpt5*#5 | NS | NS | 0.23 (6.38) | 0.27 (7.63) |
| 40-3Δ*vRpt5*::*vRpt5*<sup>40-3</sup>#1 | NS | NS | 0.30 (8.72) | NS |
| 40-3Δ*vRpt5*::*vRpt5*<sup>40-3</sup>#6 | NS | NS | 0.40 (12.14) | NS |
| 0-1 wild-type | NS | NS | NS | 0.62 (23.48) |
| 0-1::*vRpt5*<sup>40-3</sup>#10 | 0.17 (4.59) | 0.24 (6.82) | NS | NS |
| 0-1::*vRpt5*<sup>40-3</sup>#15 | 0.15 (4.00) | 0.22 (6.21) | NS | NS |

When the CT population was inoculated with the complementation mutants (40-3Δ*vRpt5*::*vRpt5*^40-3^#1 and 40-3Δ*vRpt5*::*vRpt5*^40-3^#6) no significant association with *Rpt5* was identified, but the association remained on Chr3HL (Fig. 4a, Table 1, Table S4), all indicating that *vRpt5* was genetically associated with *Rpt5* on Chr6H.

In parallel disease assays, the CT population was inoculated with wild-type 0-1 and the *vRpt5* gain-of-function mutants (0-1::*vRpt5*^40-3^#10 and 0-1::*vRpt5*^40-3^#15). QTL analysis showed that 0-1 produced a significant association with *Rpt5* on Chr6H (Fig. 4b, Table 1, Table S4). However, upon inoculation with each of the *vRpt5* gain-of-function mutants, no significant association with *Rpt5* was identified, but novel QTL were identified on Chr1H and on the distal end of the long arm of Chr3H, distinct from the previously identified proximal Chr3HL QTL (*Rpt1*), induced by the isolate 40-3 (wild-type and mutants), whereby the resistance alleles at both Chr1H and Chr3HL distal were contributed by CI5791 (Fig. 4b, Table 1, Table S4).

These results indicate that the effector gene *vRpt5* genetically interacts with the dominant resistance locus *Rpt5* on barley Chr6H allowing the fungus to overcome *Rpt5*-mediated resistance and colonize barley leaves.

### Post-penetration *vRpt5* expression is concurrent with necrotic lesion formation

To characterize the CDS and UTRs in the *vRpt5* transcribed region we performed RACE-PCR (Fig. S7). Despite several attempts, we were not successful in determining the 5’ UTR end, possibly due to the presence of secondary RNA structures that prevented the RACE adapter from ligating at the 5’ mRNA end (Lama *et al*., 2019). Therefore, tandem primers and standard nested PCR were used to determine the 5’ UTR approximate end (Fig. S7). The combined results of the RACE-PCR at the 3’ UTR’s end and standard nested PCR at the 5’ UTR’s end allowed us to identify one CDS for protein translation in the transcribed region that corresponded to the *in-silico* predicted *vRpt5* CDS (Fig. S7, Dataset S1).

On the barley line Beecher (*rpt5*) *vRpt5* transcripts were detected only in wild-type 40-3, complementation mutants, and in 0-1 gain-of-function mutants, indicating that the wild-type 0-1 harbors a non-functional *vRpt5* allele because of the start-codon-lost mutation (Fig. 1b, Fig. S8). The expression profile of *vRpt5* throughout the infection cycle was analyzed via RT-qPCR using CI5791 leaves inoculated with wild-type 40-3 collected at different time points (Fig. 5, Table S5). Transcript levels increased between 4 and 12 hpi, continued to rise through 48-72 hpi, and remained elevated thereafter, reaching the highest observed mean at 120 hpi. By 168 hpi, once the typical net-like necrotic lesions had developed, *vRpt5* expression declined significantly relative to 120 hpi.

**Fig. 5.**
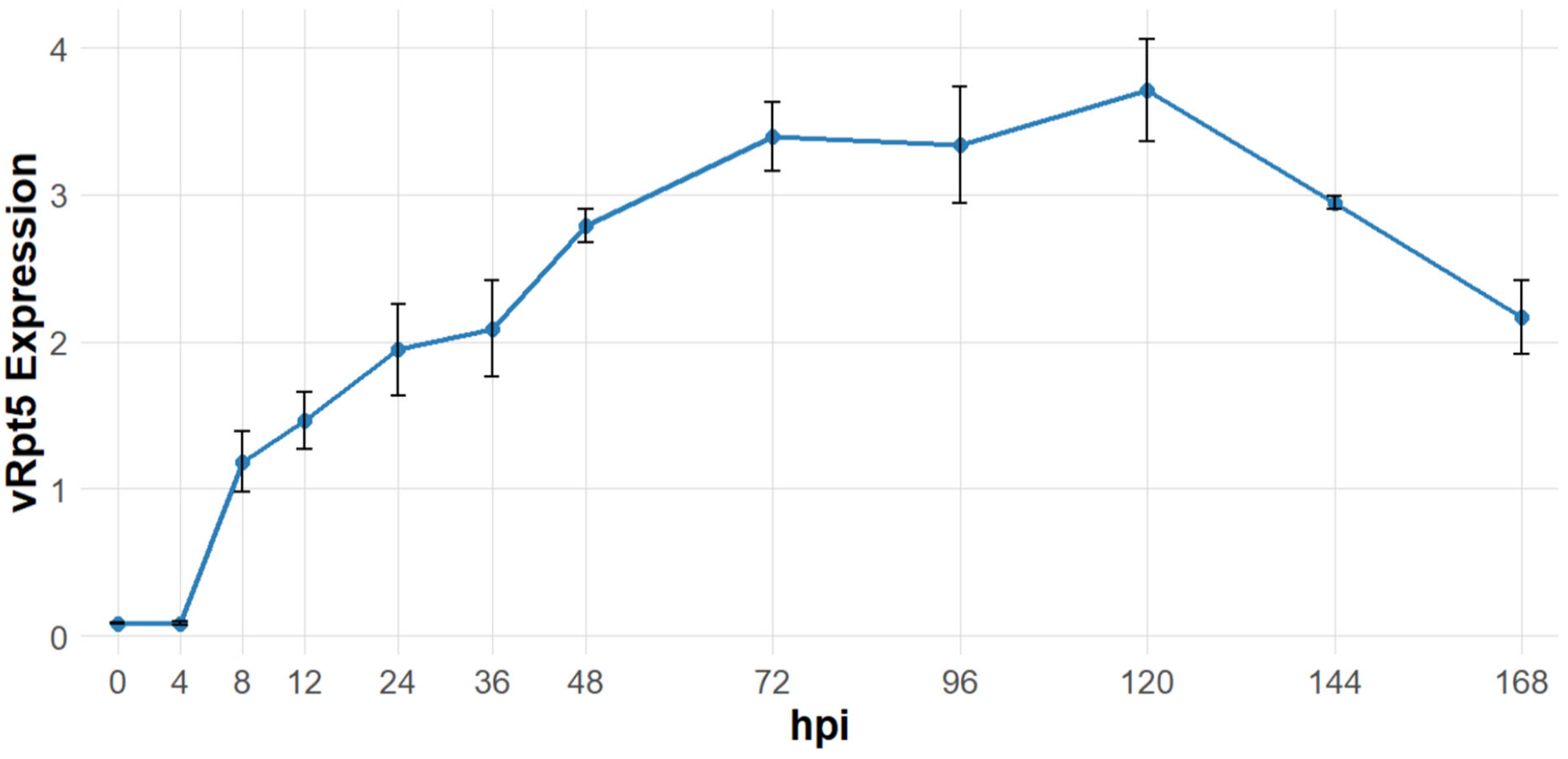
Temporal expression profile of *vRpt5* on barley line CI5791 inoculated with *P. teres* f. *teres* isolate 40-3 wild-type. The *x*-axis shows the sample collection points in hours post-inoculation (hpi) for RT-qPCR, and the *y*-axis represents the relative expression of *vRpt5*. Error bars represent the standard error of mean (SEM) from three biological replications for each time point. Created in BioRender. Malvestiti, M. (2026) https://BioRender.com/3ger499.

### *vRpt5* promotes mesophyll colonization and its absence results in hyphal breakdown

We analyzed the effect of *vRpt5* on colonization of barley line CI5791 (harbors *Rpt5*) at 4, 24, 48, 72, 96, and 120 hpi. Wild-type 40-3 and 0-1 were compared to the *vRpt5* disruption mutant 40-3Δ*vRpt5*#2 and gain-of-function mutant 0-1::*vRpt5*^40-3^#10, respectively. By 24 hpi, all isolates formed an appressoria-like structure through which they penetrated epidermal cells. At 48 hpi, all isolates established an intracellular vesicle (IV) and appendages (IA) in the epidermal cell and penetrated the mesophyll where intercellular hyphae grew parallel to the leaf length (Fig. 6a; Nelson *et al*., 2026). In leaves inoculated with 40-3, 40-3Δ*vRpt5*#2 and 0-1::*vRpt5*^40-3^#10 hyphal stratification (HS), and pericellular encasement (PE) were observed (Fig. 6a; Nelson *et al*. 2026). However, wild-type 40-3 and 0-1::*vRpt5*^40-3^#10 had visibly formed more intercellular hyphae than 40-3Δ*vRpt5*#2 and 0-1 wild type (Fig. 6a). Epidermal cells penetrated by wild-type 0-1 and 40-3Δ*vRpt5*#2 appeared darkened under 488 nm excitation in the epi-fluorescence “Locate Mode” (Fig. 6a). This darkening may be associated with light absorption or fluorescence quenching due to phenolic accumulation (Koga *et al*., 1988; Hückelhoven *et al*., 1999; Hamany Djande *et al*., 2023). Macroscopically, small circular lesions were present on all inoculated leaves (Fig. 6a).

**Fig. 6.**
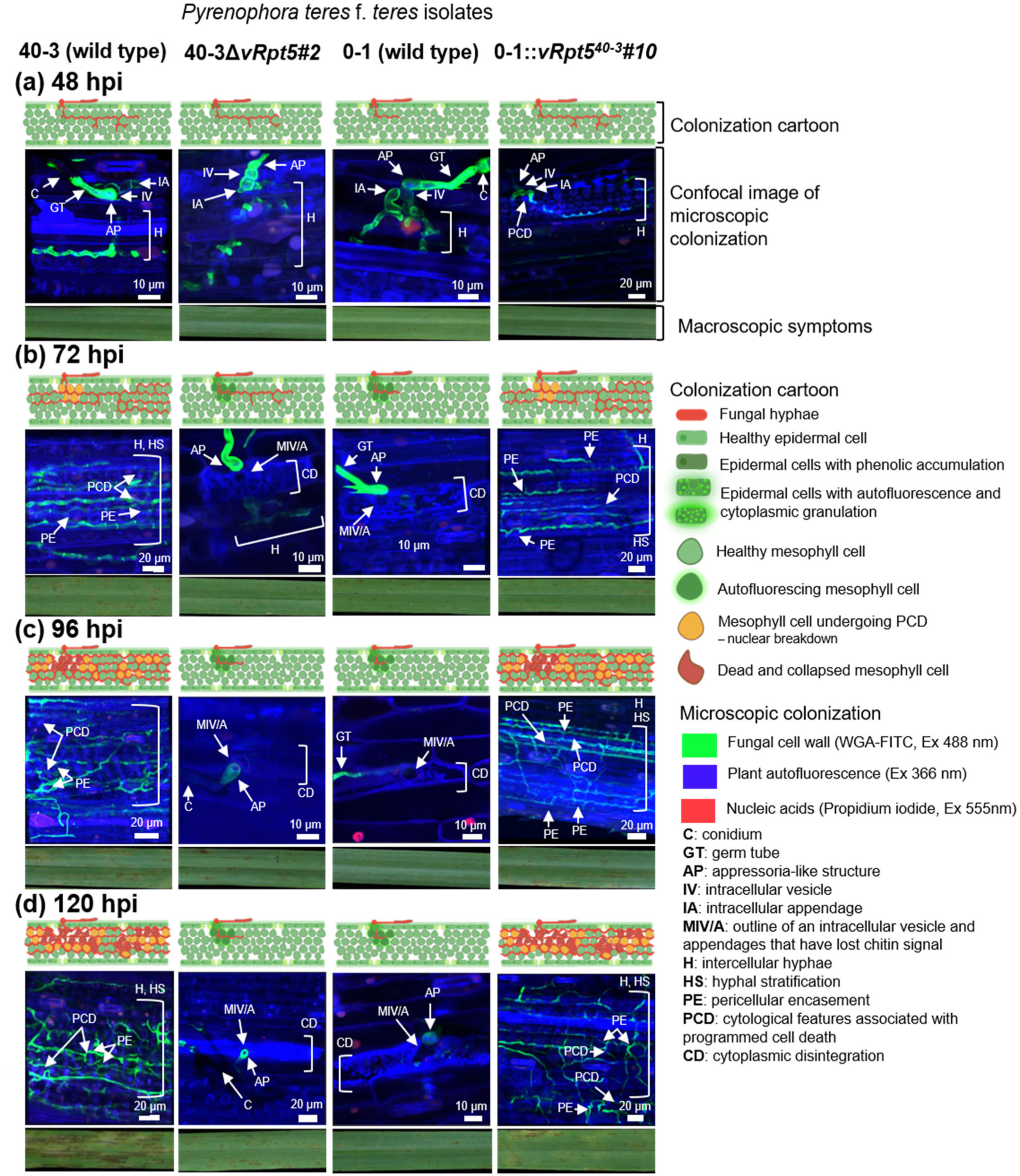
Colonization of barley line CI5791 by *P. teres* f. *teres* isolates carrying or lacking *vRpt5*, from 48 through 120 hours post-inoculation (hpi). Columns show the type of isolate, and rows show the timepoints. (**a**) At 48 hpi, all isolates formed IV and IA in epidermal cells and began mesophyll colonization, more extensively for 40-3 and 0-1::*vRpt5*^40-3^#10 (with HS and PE). Lesions were small and circular. (**b-d**) Isolates lacking *vRpt5* (40-3Δ*vRpt5*#2, 0-1) penetrated darkened epidermal cells that showed autofluorescence and granulation (CD), IV/IA lost chitin signal (MIV/A), and intercellular hyphae were stunted. Lesions remained small and circular through 120 hpi. In isolates carrying *vRpt5* (40-3, 0-1::*vRpt5*^40-3^#10), hyphae colonized all mesophyll layers with abundant HS, PE and cell death and many collapsed mesophyll cells by 120 hpi. Lesions progressed from necrotic strips (**b**) to coalescing (**c**) and net-like necrotic lesions with chlorosis (**d**) but were less severe for 0-1::*vRpt5*^40-3^#10 compared to 40-3. Created in BioRender. Nelson, A. (2026) https://BioRender.com/9n3hd81, https://BioRender.com/8ss9i5u.

At 72 hpi, wild-type 40-3 and 0-1::*vRpt5*^40-3^#10 progressed in mesophyll colonization both parallel and perpendicular to the leaf length, and examples of HS, PE, and nuclear degradation, a PCD hallmark (Danon *et al*., 2000; Dominguez & Cejudo, 2015), were observed throughout the mesophyll (Fig. 6b). Additionally, lesions caused by wild-type 40-3 and 0-1::*vRpt5*^40-3^#10 expanded and were surrounded by chlorosis (Fig. 6b). By contrast, 40-3Δ*vRpt5*#2 and wild-type 0-1 showed no chitin fluorescence (WGA-FITC, ex. 488nm) for either the IV or IA at 72 hpi, and the epidermal cells showed increased autofluorescence (ex. 358 nm, em. 430-470 nm) and granulation (Fig. 6b). Loss of chitin signal pointed to the degradation of hyphal cell walls inside the epidermal cells. Intercellular hyphae in the mesophyll persisted as remnants but did not expand beyond their 48 hpi extent. Through 120 hpi, leaves inoculated with 40-3Δ*vRpt5*#2 and wild-type 0-1 showed autofluorescence in epidermal cells and granulation continued to intensify, consistent with cytoplasmic disintegration observed during PCD (Kita *et al*., 1981; Galluzzi *et al*., 2018), and no further mesophyll colonization was observed (Fig. 6b–d). Macroscopically, lesions caused by 40-3Δ*vRpt5*#2 and wild-type 0-1 did not expand through 120 hpi (Fig. 6b–d).

Conversely, at 96 hpi, wild-type 40-3 and 0-1::*vRpt5*^40-3^#10 extensively colonized the mesophyll, with HS, PE, and PCD throughout the deeper mesophyll layers, although colonization by 0-1::*vRpt5*^40-3^#10 was slower than 40-3 wild type (Fig. 6c). At 120 hpi, wild-type 40-3 and 0-1::*vRpt5*^40-3^#10 had extensively colonized the mesophyll, with many dead and collapsed cells (Fig. 6d), and macroscopic lesions continued to expand to form characteristic net-like necrotic pattern (Fig. 6c–d). Collectively, while all isolates successfully penetrated the epidermal cells and reached the mesophyll by 48 hpi, only the *vRpt5*-expressing wild-type 40-3 and 0-1::*vRpt5*^40-3^#10 could progress extensively into the mesophyll and induce the formation of expanding net-like necrotic lesions on the lamina, indicating that they had successfully overcome *Rpt5*-mediated resistance.

### RIP-mutation leakage caused pseudogenization of *vRpt5* in 0-1

Repeat-induced point mutation (RIP) is an ascomycete genome-defense mechanism that recognizes repetitive DNA sequences and converts C/G base pairs to T/A, potentially affecting expression of the repetitive sequence (Selker *et al*., 1987; Hane *et al*., 2014). RIP may also affect adjacent single-copy sequences, a phenomenon known as RIP leakage (Irelan *et al*., 1994; Hane *et al*., 2008). Alignment of *vRpt5* in 40-3 and 0-1 revealed 17 RIP-associated mutations in 0-1, including loss of the start codon, suggesting RIP-mediated pseudogenization of *vRpt5* (Fig. 1b). Analysis of the 21 kb genomic window containing *vRpt5* in 40-3 identified an AT-rich region positioned upstream of *vRpt5* (from 0 to 10 kb, Fig. 7, purple box), that contained multicopy sequences whose 1-kb intervals matched multiple locations across all 12 chromosomes in both isolates (Table S6). This region showed RIP composite index values >1.0 and GC content <50% for both isolates, identifying it as the likely RIP source (Fig. 7). By contrast, RIP activity decreased toward the GC- and gene-rich region (from 10 to 21 kb), although RIP index at the *vRpt5* locus remained higher in 0-1 compared to 40-3 (Fig. 7, Table S6). These results suggest that although RIP leakage occurred in both isolates, selection pressure imposed by *Rpt5* may have prevented the accumulation of RIP mutations in 40-3, thereby maintaining a functional *vRpt5* allele.

**Fig. 7.**
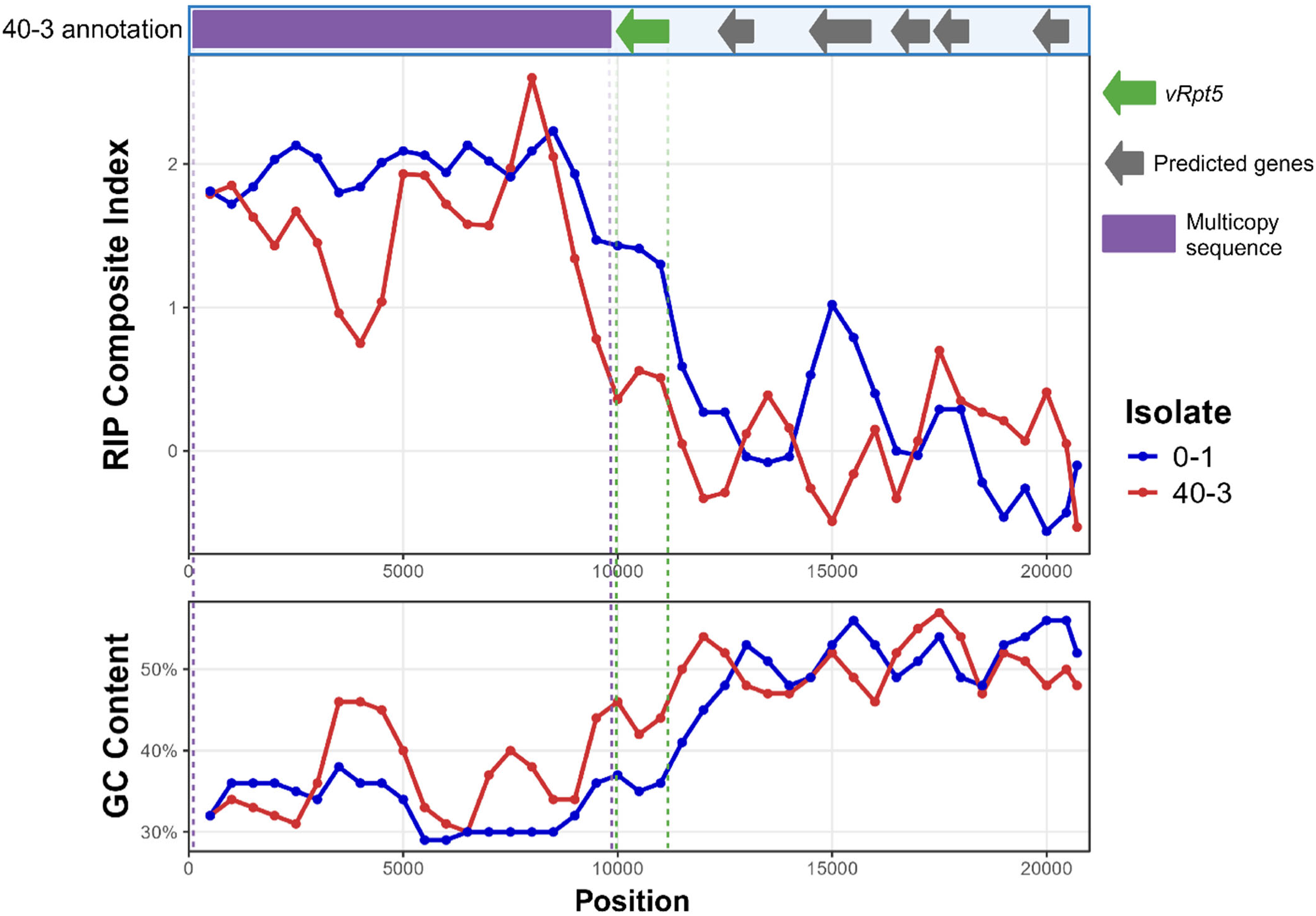
RIP mutation analysis of the 21 kb window on Chr1 containing *vRpt5* in *P. teres* f. *teres* isolates 40-3 and 0-1. The top annotation bar shows the 21 kb genomic position and annotations for *vRpt5* (green arrow), other predicted genes (grey arrows), and an AT-rich multicopy sequence (purple box). Variation in RIP composite index values (upper plot) and GC content (lower plot) is shown on the *y*-axis, while the position of the annotated 21 kb window is indicated on the *x*-axis. RIP composite index values > 0 indicate RIP activity. Created in BioRender. Malvestiti, M. (2026) https://BioRender.com/4a2c3co.

### Biochemical properties and structural prediction of mature vRpt5

*vRpt5* is predicted to encode for a 69 amino acid precursor protein which includes a 19 amino acid predicted SP and a resulting 50 amino acid mature peptide (Fig. 8a, Fig. S9). The mature peptide has a predicted monoisotopic mass of 5.28 kDa, an isoelectric point of 6.57, and a GRAVY score of -0.596 indicating hydrophilicity. vRpt5 is predicted to contain three phosphorylation sites at amino acid residue Thr3, Thr39 and Ser46, and no glycosylation sites. AlphaFold3 modelled vRpt5 as a compact central domain that comprises a triple-stranded antiparallel β-sheet, flanked by a Pro-rich N-terminal (residues 1–13) and a Gly-rich C-terminal extension (residues 37–50) (Fig. 8b). The mature peptide harbors six Cys residues predicted to form three disulfide bonds C1-C4 (Cys14-Cys27), C2-C5 (Cys20-Cys31), C3-C6 (Cys26-Cys36), consistent with a cystine-knot motif (Fig. 8c, Pallaghy *et al*. 1994). No structural homologs were identified using online databases. However, based on an AI-assisted analysis, the *Fulvia fulva* effector Avr9 (van den Hooven *et al*., 2001) and the *Melampsora larici-populina* effector MLP124266 (De Guillen *et al*., 2019) were predicted to share structural homology with vRpt5.

**Fig. 8.**
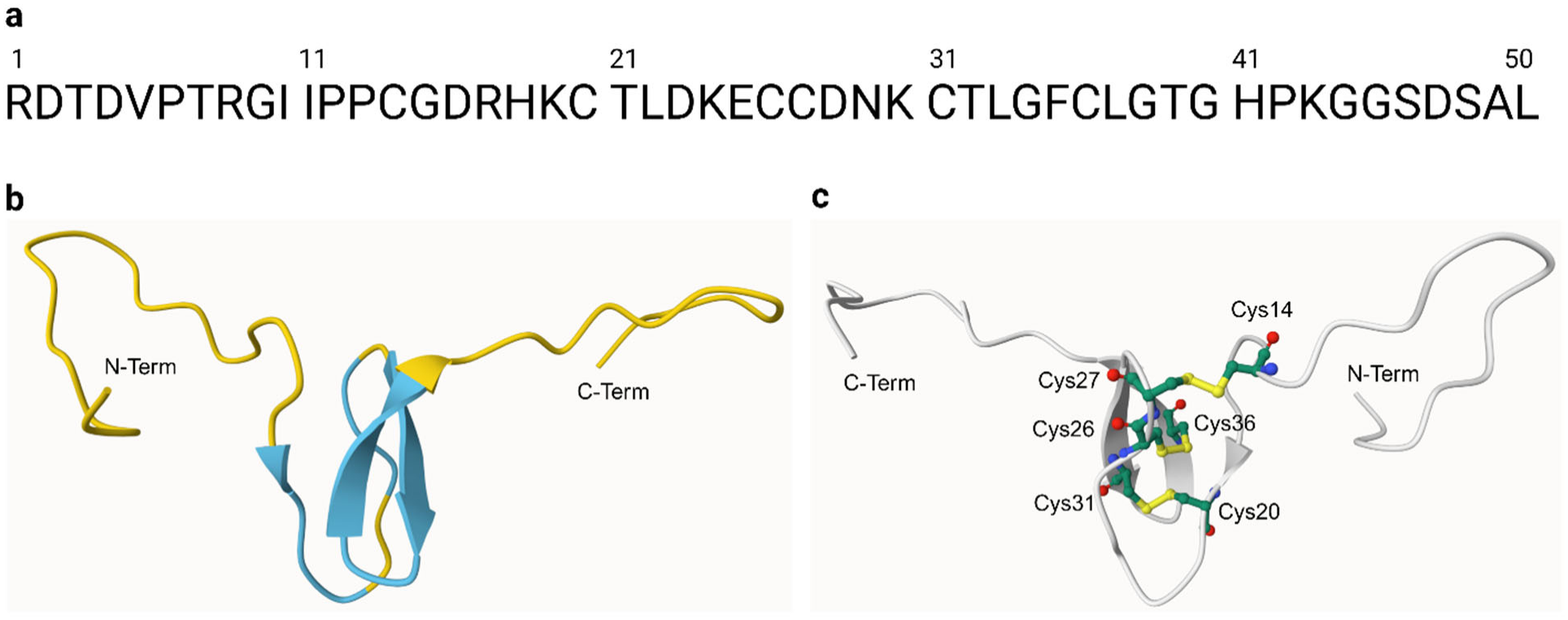
vRpt5 mature effector peptide. (**a**) Amino acid sequence of vRpt5. Amino acids are numbered starting from the N-terminal residue of the mature peptide (corresponding to residue Arg-20 of the full-length sequence). (**b**) AlphaFold3 model showing the predicted structure of the mature vRpt5 peptide with N- and C-terminal hypervariable regions flanking a compact central domain containing three β-strands indicated by the light blue antiparallel arrows. (**c**) Predicted position of Cys residues and disulfide connectivity indicated in yellow, forming a central cystine knot in the mature vRpt5 peptide. Created in BioRender. Malvestiti, M. (2026) https://BioRender.com/ip20ke2.

### vRpt5 peptide promotes disease in the presence of *Rpt5* resistance

To investigate the effect of vRpt5 on barley leaf tissue, we heterologously expressed the mature vRpt5 peptide, and obtained a partially purified vRpt5 sample that was tested in leaf infiltration assays (Fig. S10). When vRpt5 was infiltrated into barley leaves, no chlorotic or necrotic response was observed (Fig. S10). To assess whether the obtained vRpt5 peptide was active and could promote disease in the presence of *Rpt5*, we inoculated wild-type 0-1 (lacking *vRpt5*) on the *Rpt5*-lines Heartland and CI5791. 24 h after inoculation, leaves were infiltrated with different samples. At 7 dpi, leaves infiltrated with mock (MES + DTT) and with DTT-treated vRpt5 samples showed substantially milder NFNB symptoms compared to leaves infiltrated with untreated vRpt5 (Fig. 9). As observed upon inoculation of the *vRpt5* gain-of-function mutants (Fig. 3), vRpt5 provided a stronger contribution to disease on barley line Heartland compared to CI5791 (Fig. 9). These results indicate that vRpt5 does not act as a necrotrophic effector but contributes to disease by allowing the fungus to overcome *Rpt5*-mediated resistance.

**Fig. 9.**
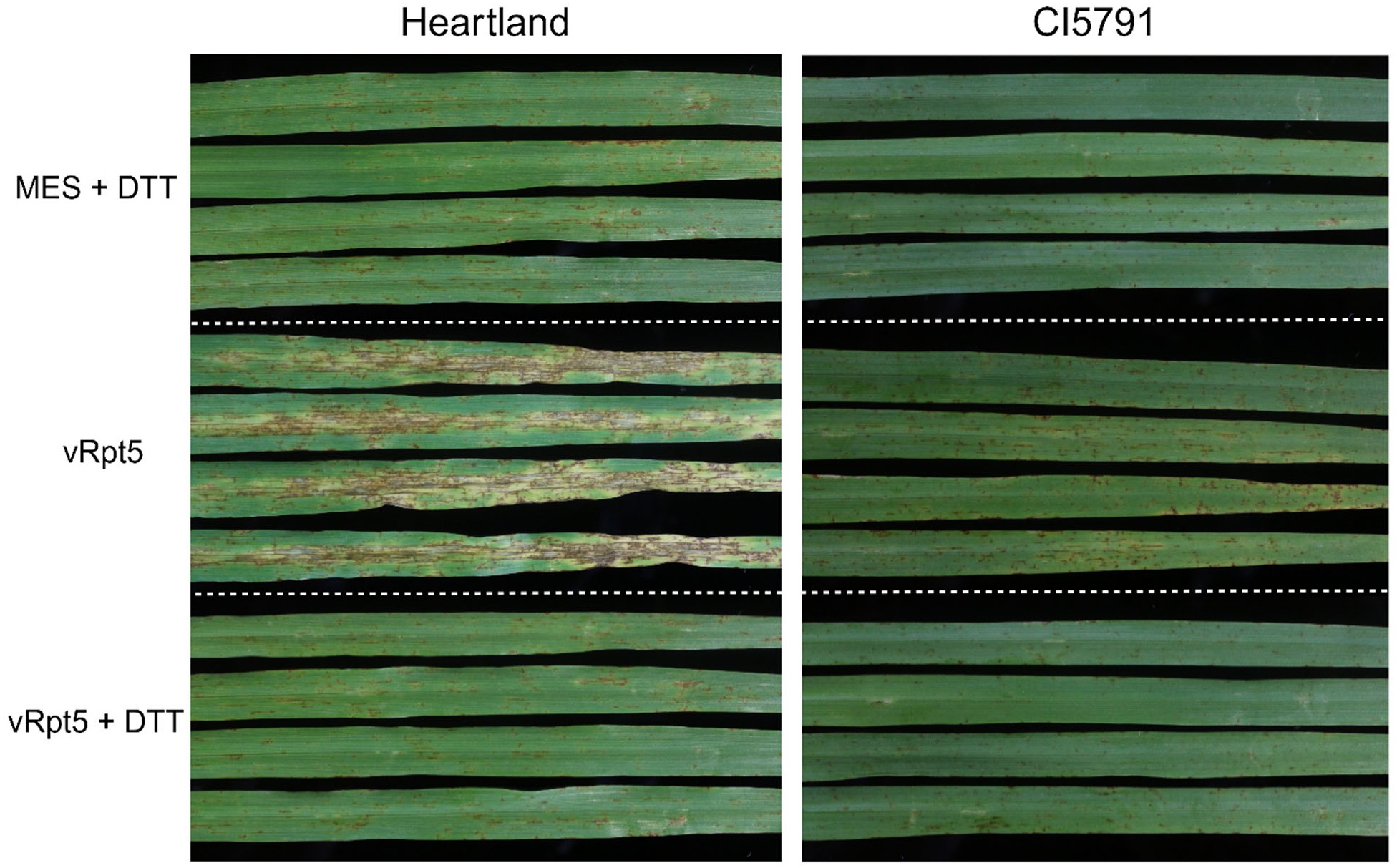
vRpt5 effector activity. NFNB symptoms observed at 7 dpi on leaves of barley lines Heartland and CI5791 inoculated with *P. tere*s f. *teres* isolate 0-1 wild-type upon leaf infiltration with MES buffer and DTT (mock infiltration), with partially purified vRpt5, and with vRpt5 upon DTT treatment. Leaf infiltrations were performed on three different spots of the lamina 24 h after fungal inoculation. For each barley line, four representative leaves infiltrated with each respective sample are shown. Created in BioRender. Malvestiti, M. (2026) https://BioRender.com/t6w51hd.

## Discussion

To promote disease, necrotrophic fungal pathogens often secrete effectors that induce host PCD by targeting dominant susceptibility genes in an inverse gene-for-gene manner (Friesen & Faris, 2021; Liu *et al*., 2015). Although *P. teres* f. *teres* has been classified as a necrotrophic pathogen, the barley–*P. teres* f. *teres* interaction is characterized by both dominant susceptibilities and dominant resistances (Clare *et al*., 2020). This study identifies and functionally characterizes the effector gene *vRpt5* that allows *P. teres* f. *teres* to circumvent barley immunity by overcoming the broadly deployed and highly effective resistance gene *Rpt5*.

### Underlying genetic factors beyond *Rpt5* resistance

The effector gene *vRpt5* was identified through an integrated approach that included QTL, GWAS, transcriptomic and a new effector prediction pipeline (Fig. 1). The contribution to fungal virulence of *vRpt5* was validated via gene disruption, complementation, and gain-of-function fungal mutants that were tested on different barley lines harboring *Rpt5*. Functional *vRpt5* conferred higher virulence on *Rpt5*-lines, and the QTL pattern of a barley population segregating for *Rpt5* provided evidence of a specific genetic interaction between *vRpt5* and the *Rpt5* locus on barley Chr6H (Figs. 2–4). In 40-3, loss of *vRpt5* restored the *Rpt5* association, whereas complementation re-abolished it, but in all cases, the Chr3HL/*Rpt1* association remained present indicating that *vRpt5* is specifically responsible for circumventing *Rpt5*-mediated resistance.

Analogously, *vRpt5*^40-3^ gain-of-function in the avirulent isolate 0-1 eliminated the *Rpt5* association observed with the wild-type isolate. *vRpt5*^40-3^ gain-of-function isolates showed significantly higher virulence on Heartland and ND-Genesis compared to CI5791 and CI9819 (Fig. 3), indicating that CI5791 and CI9819 may harbor additional resistances and/or lack susceptibilities present in Heartland and ND-Genesis that affect virulence after *Rpt5* resistance has been overcome. Consistent with this interpretation, QTL analysis revealed two additional loci associated with CI5791 resistance on Chr1H and distal Chr3HL, with the latter being distinct from the Chr3HL/*Rpt1* association detected with 40-3. These loci appear to limit virulence even in the presence of functional *vRpt5*, although it remains unresolved whether their contribution to the phenotypic variation derives from genetic epistasis or phenotypic masking due to a small population size.

The phenotype observed on Heartland might indicate that *vRpt5* corresponds to the locus *Avr_Heartland_* identified by Beattie *et al*., (2007). Although that was named according to the avirulent phenotype of the Canadian *P. teres* f. *teres* isolate WRS 1906 on Heartland, our results suggest that *Avr_Heartland_* represents an active virulence that enables infection on Heartland by overcoming *Rpt5*-mediated resistance. Therefore, *P. teres* f. *teres* isolates from North America, not included in our global *P. teres* f. *teres* population, may harbor a functional *vRpt5* allele. Since *Avr_Heartland_* was not cloned in the earlier study, this hypothesis remains to be tested.

### vRpt5 functions during mesophyll colonization and counteracts *Rpt5*-mediated resistance

Despite its specific genetic interaction with *Rpt5*, expression of *vRpt5* does not appear to be induced by the presence of *Rpt5*, since *vRpt5* transcripts were detected also upon 40-3 inoculation on the barley line Beecher (*rpt5*). Moreover, *vRpt5* was not necessary to cause expanding necrotic lesions on a barley line lacking *Rpt5* resistance, supporting the hypothesis that *P. teres* f. *teres* uses other necrotrophic effectors to induce PCD to complete its infection cycle (Clare *et al*., 2020). However, analogous to the infection-upregulated effector genes in the wheat fungal pathogen *Zymoseptoria tritici* (Meile *et al*., 2025), *vRpt5* expression was observed only in infected host tissue, with no *vRpt5* RNAseq reads being detected from *in-vitro* fungal cultures, indicating that *vRpt5* expression is host-dependent under the described experimental conditions. The specific host signal inducing *vRpt5* expression remains unknown.

The expression profile and microscopy data presented here suggest that *vRpt5* is not required for penetration and colonization of the first epidermal cell nor is it required for initial entry into the mesophyll layer. However, vRpt5 is essential for preventing hyphal breakdown due to the *Rpt5*-mediated defense response, thereby allowing extensive mesophyll colonization (Fig. 5-6). *vRpt5* expression increased between 36 and 72 hpi. This spike occurs right after penetration of epidermal cells and coincides with progressing mesophyll colonization (Nelson *et al*., 2026). Although isolates lacking *vRpt5* were still able to form intracellular infection structures in epidermal cells and reach the mesophyll, absence of *vRpt5* resulted in hyphal degradation, PCD in penetrated epidermal cells, and halted further mesophyll colonization.

The arrested infection observed in the absence of *vRpt5* is phenotypically reminiscent of *Mla*-mediated barley resistance to *Blumeria graminis* f. sp. *hordei*, where differentiated haustoria and secondary hyphae could be established in penetrated epidermal cells, before localized defense responses, including PCD, stopped further fungal proliferation (Hückelhoven *et al*., 1999; Hückelhoven & Panstruga, 2011).

Based on these considerations, vRpt5 is likely involved in the suppression of *Rpt5*-mediated defense responses that are activated in penetrated epidermal cells. vRpt5 may function within epidermal cells to prevent pathogen recognition or may prevent activation of the defense response through direct binding and stabilization of *Rpt5*. Analogous situations have been reported in the *Leptosphaeria maculans*-canola interaction, in which the effector AvrLm4-7 suppresses the *Rlm3*-mediated recognition of the effector AvrLm3 (Plissonneau *et al*., 2016), and in the *Fusarium oxysporum* f. sp. *lycopersici*-tomato pathosystem where the effector Avr1 prevents *I-3*-mediated recognition of AVR3 effector (Rep *et al*., 2005; Houterman *et al*., 2008). This early suppression of resistance would occur before the induction of the defense responses that results in hyphal breakdown (e.g. production of chitinases, glucanases and peptidases) and PCD in epidermal cells. Immunolocalization and protein-protein interaction assays will reveal the physical location and the target of vRpt5 during infection.

Alternatively, vRpt5 may suppress *Rpt5*-mediated resistance by targeting a host-derived immune signaling/regulatory component downstream of *Rpt5*. This activation would occur after the recognition of the pathogen, thereby inhibiting the induction of the defense responses that, in the absence of *vRpt5*, caused hyphal breakdown and PCD in epidermal cells. Comparable mechanisms have been reported for the *Phytophthora infestans* effector AVR3a, which suppresses INF1-triggered immunity by stabilizing the potato E3 ubiquitin ligase CMPG1 (Bos *et al*., 2010) and for the *F. fulva* effector Avr2 that inhibits the apoplastic tomato cysteine protease Rcr3 required for basal immune signaling (van Esse *et al*., 2008; Paulus *et al*., 2020). This hypothesis could be tested through histological and transcriptomic/metabolomic analysis to quantify *Rpt5*-dependent induction of defense responses such as hormones biosynthesis, early ROS and antifungals accumulation, calcium fluxes, MAPK phosphorylation, and differential regulation of pathogenesis-related proteins, in the presence and absence of *vRpt5*.

### Structural and functional evidence support vRpt5 as a putative immune suppressing knottin-like effector

Further evidence that vRpt5 may interfere with *Rpt5*-mediated resistance came from leaf infiltrations with a purified vRpt5 mature peptide (Fig. 9, Fig. S10). vRpt5 induced neither chlorosis nor necrosis, indicating that vRpt5 does not act as a conventional necrotrophic effector that induces PCD following extracellular application. (Friesen & Faris, 2021, Wolpert *et al*., 2002). However, vRpt5 enhanced disease when infiltrated into *Rpt5-*lines that were previously inoculated with the otherwise avirulent isolate 0-1. This effect was abolished by DTT treatment, indicating that the reduction of disulfide bonds within the predicted cystine-knot compromised vRpt5 structure and therefore function (Fig. 8-9). These results suggest that the predicted cystine-knot is important for vRpt5 activity and therefore, vRpt5 could be classified as a putative inhibitor cystine knot peptide (hereafter referred to as knottin; Pallaghy *et al*., 1994; Craik *et al*., 2001; Gracy *et al*., 2008; Combelles *et al*., 2008). Knottins are small (30-50 amino acids) versatile peptides characterized by three disulfide bonds forming a central cystine-knot motif that provides stability (Pallaghy *et al*., 1994; Craik *et al*., 2001; Gracy *et al*., 2008; Combelles *et al*., 2008; Kolmar, 2008). Several studies have identified knottins in the effector repertoire of plant-pathogenic fungi (Vervoort *et al*., 1997; Postic *et al*., 2018; De Guillen *et al*., 2019; Rocafort *et al*., 2022). Based on the predicted disulfide connectivity and the presence of a cystine-knot, the effector Avr9 from the tomato fungal pathogen *F. fulva* (van den Hooven *et al*., 2001) and the effector MLP124266 from the poplar rust fungus *M. larici-populina* (De Guillen *et al*., 2019) likely share structural homology with vRpt5. Because these interpretations are based on *in-silico* predictions, the proposed disulfide connectivity and cystine-knot fold of vRpt5 require experimental validation.

Interestingly, knottins acting as effectors are not limited to plant-pathogenic fungi. In fact, Rodriguez *et al*. (2025) identified four secreted knottins (KNOT1-4) in the human pathogenic yeast *Histoplasma capsulatum* that were required for colonization and lysis of macrophages. Additionally, the secreted protein evasin-3 from brown dog ticks (*Rhipicephalus sanguineus*) possesses a disulfide-stabilized knot motif and acts as an immune modulator since it suppressed CXC-chemokine-mediated host inflammation by binding CXCL8/IL-8, thereby inhibiting neutrophil recruitment (Lee *et al*., 2019). Although their chemokine-binding activity cannot be directly extrapolated to plants, evasins provide a functional analogy for peptides with a disulfide-stabilized knot motif that modulate host immunity through specific ligand interactions. Similarly, vRpt5 may suppress *Rpt5*-mediated immune signaling by binding a host ligand or regulatory component. Although these observations may suggest convergent evolution between plant and mammalian pathogens in the deployment of disulfide-stabilized peptides to manipulate host immunity, the underlying molecular mechanisms of knottin-like effectors in plant-pathogen interactions remain elusive. Investigation of the molecular target of vRpt5 and its mode of action is currently ongoing.

### Evolutionary diversification of *vRpt5* and implications for resistance breeding

Our RIP analysis of the *vRpt5* region suggests a possible mechanism for effector pseudogenization in 0-1 (Fig. 7) and in other isolates harboring a non-functional *vRpt5* allele (Fig. S5). The presence of multicopy sequences upstream of *vRpt5*, and the elevated RIP index, points to RIP leakage into adjacent single-copy DNA. In 0-1, this process may have generated multiple mutations, including loss of the start codon, resulting in *vRpt5* pseudogenization. By contrast, selection pressure imposed by *Rpt5* may have induced maintenance of a functional *vRpt5* allele in the Moroccan *P. teres* f. *teres* population. This interpretation is consistent with studies of *L. maculans* and other plant-pathogenic ascomycetes, in which repeat-associated genome compartments have been shown to drive effector diversification (Rouxel *et al*., 2011; Rouxel & Balesdent, 2017; Derbyshire *et al*., 2017; Badet & Croll, 2025).

In conclusion, this study provides evidence that *P. teres* f. *teres* uses distinct but complementary virulence strategies to infect barley. The fungus combines effector-mediated circumvention of dominant resistances with necrotrophic effectors that promote disease by targeting dominant susceptibilities. Therefore, breeding programs should focus on pyramiding genetically distinct resistances, such as *Rpt1* and *Rpt5*, because none of the isolates tested here could overcome both sources simultaneously. Additionally, breeders must eliminate susceptibilities, including those at the *Spt1* locus (Liu *et al*., 2010; Richards *et al*., 2016) and possibly the newly identified loci on Chr1H and Chr3H. Together, this approach provides a durable strategy to reduce NFNB incidence.

## Acknowledgements

The authors are grateful to Sajid Rehman for contributing the Moroccan *P. teres* f. *teres* isolates used in this study. We would also like to thank Danielle Holmes and Zengcui Zahng for their technical assistance.

AI-assisted analysis was conducted using OpenAI GPT-5.6 Luna (USAi, 2026) as auxiliary tool to identify structural homologs of vRpt5 mature peptide. All AI-generated outputs were reviewed and validated by the authors, who confirmed the accuracy of the interpretations.

## Competing interests

The authors declare that they have no competing interests

## Research fundings

This work was supported in part by the U.S. Department of Agriculture, Agricultural Research Service through project 3060-22000-051-000D.

Research was supported by the NSF/NIFA-AFRI Plant Biotic Interaction program of the National Science Foundation (award #1759030) and the USDA, National Institute of Food and Agriculture (award #2018-67014-28491).

## Author contributions

MCM and TLF designed the research. MCM, ACN, RMS and JS performed the research, data analysis, and interpretation. MCM and TLF wrote and organized the manuscript. PB provided supervision for microscopy work. RSB and TLF obtained research fundings. ZL and RSB contributed to the review of the manuscript. All authors edited and approved the manuscript.

## Data availability

The reference quality genome sequence and PacBio RNAseq reads for MorSM40-3 can be found in NCBI under the BioProject PRJNA1515179. Illumina reads of each GWAS isolate can be found in NCBI under the Bioproject: PRJNA923641. The reference sequence of *vRpt5*^40-3^ was deposited under the GenBank accession no. QB328750 (link accessible upon study publication).

## Supporting Information

**Fig. S1** CRISPR-Cas9-mediated gene disruption

**Fig. S2** CRISPR-Cas9-mediated gene complementation

**Fig. S3** CRISPR-Cas9-mediated gain-of-function

**Fig. S4** Molecular characterization of fungal mutants

**Fig. S5** *vRpt5* haplotype alignment

**Fig. S6** Infection assays on Beecher

**Fig. S7** *vRpt5* RACE-PCR

**Fig. S8** *vRpt5* RT-PCR

**Fig. S9** vRpt5 Alphafold3 model

**Fig. S10** vRpt5 heterologous expression

**Table S1** GWAS data

**Table S2** List of primers

**Table S3** Disease reaction scores and statistics of barley parental lines and RIL population

**Table S4** QTL and marker analysis of barley RIL population

**Table S5** *vRpt5* expression analysis and statistics

**Table S6** Repeat induced point mutation analysis

**Method S1** Fungal cultures and disease assays

**Method S2** Genome assembly and RNAseq

**Method S3** Fungal transformation

**Method S4** Confocal microscopy

**Method S5** Protein expression

**Dataset S1** *vRpt5* DNA sequence

## Notes

### Competing Interest Statement

The authors have declared no competing interest.

