## Supplementary Figures and Methods for "*Pyrenophora teres* f. *teres* deploys the effector vRpt5 to defeat *Rpt5*-mediated resistance in barley"

### *New Phytologist* Supporting Information

*Corresponding author: T. L. Friesen; E-mail: timothy.friesen@usda.gov

Article acceptance date: Click here to enter a date.

The following Supporting Information is available for this article:

**Fig. S1** CRISPR-Cas9-mediated gene disruption

**Fig. S2** CRISPR-Cas9-mediated gene complementation

**Fig. S3** CRISPR-Cas9-mediated gain-of-function

**Fig. S4** Molecular characterization of fungal mutants

**Fig. S5** *vRpt5* haplotype alignment

**Fig. S6** Infection assays on Beecher

**Fig. S7** *vRpt5* RACE-PCR

**Fig. S8** *vRpt5* RT-PCR

**Fig. S9** vRpt5 Alphafold3 model

**Fig. S10** vRpt5 heterologous expression

**Table S1** GWAS data

**Table S2** List of primers

**Table S3** Disease reaction scores and statistics of barley parental lines and RIL population

**Table S4** QTL and marker analysis of barley RIL population

**Table S5** vRpt5 expression analysis and statistics

**Table S6** Repeat induced point mutation analysis

**Method S1** Fungal cultures and disease assays

**Method S2** Genome assembly and RNAseq

**Method S3** Fungal transformation

**Method S4** Confocal microscopy

**Method S5** Protein expression

**Dataset S1** v*Rpt5* DNA sequence

**Fig. S1** Generation of *vRpt5* gene disruption mutants in *P. teres* f. *teres* isolate 40-3 wild type (Δ*vRpt5*#2 *and* Δ*vRpt5*#5) via CRISPR-Cas9 mediated transformation. The start codon and the first 38 bp of the predicted sequence of the signal peptide (SP) for secretion were replaced by introducing the nourseothricin resistance cassette (*Nat1*^R^) as the selectable marker. The purple dashed lines indicated the position of the 40 bp long flanking sequences used to achieve homologous recombination with the DNA repair template (DRT). Created in BioRender. Malvestiti, M. (2026) https://BioRender.com/p1ywedm.

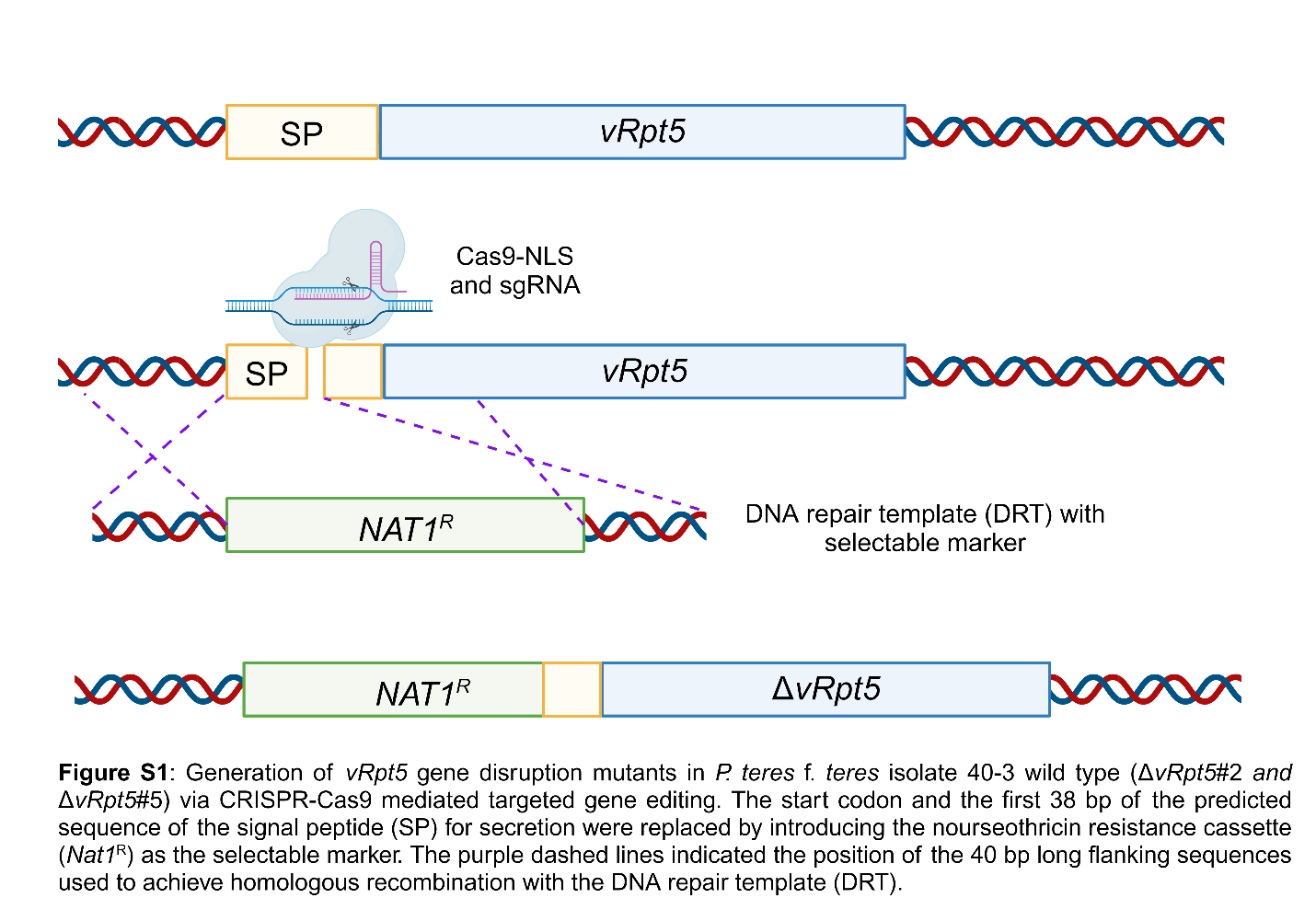

**Fig. S2** Generation of *vRpt5* complementation mutants (Δ*vRpt5*::*vRpt5*^40-3^#1 and Δ*vRpt5*::*vRpt5*^40-3^#6) in *P. teres* f. *teres* isolate 40-3Δ*vRpt5*#2 via CRISPR-Cas9 mediated co-transformation. The nourseothricin resistance cassette (*Nat1*^R^) was replaced by the *in vitro* synthesized *vRpt5*^40-3^ construct to restore *vRpt5* function at its native position and the Hygromycin B (*hph*) resistance cassette was introduced at an intergenic region (IGR) 2.5 kb downstream of the effector gene as the selectable marker. The purple dashed lines indicated the position of the flanking sequences used to achieve homologous recombination with the two DNA repair templates (DRT). Created in BioRender. Malvestiti, M. (2026) https://BioRender.com/z00un9e.

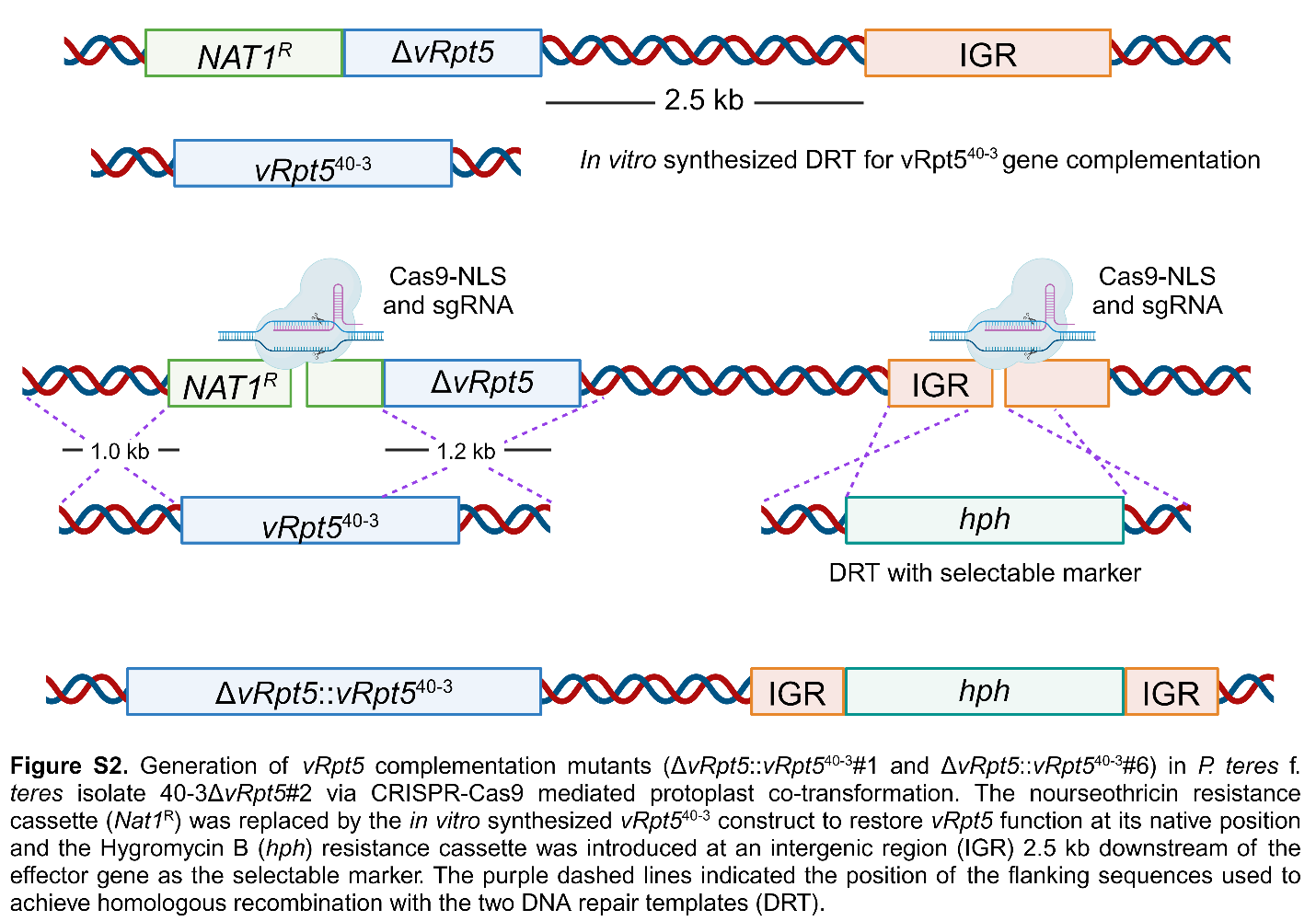

**Fig. S3** Generation of *vRpt5* gain-of-function mutants in *P. teres* f. *teres* isolate 0-1 wild type (0-1::*vRpt5*^40-3^#10 and 0-1::*vRpt5*^40-3^#15) via CRISPR-Cas9 mediated co-transformation. The non-functional *vRpt5* allele in 0-1 was replaced by the *in vitro* synthesized *vRpt5*^40-3^ construct to introduce the functional *vRpt5* allele at the position syntenic to *vRpt5* in 40-3, and the Hygromycin B (*hph*) resistance cassette was introduced at an intergenic region (IGR) 2.5 kb downstream of the effector gene as the selectable marker. The purple dashed lines indicated the position of the flanking sequences used to achieve homologous recombination with the two DNA repair templates (DRT). Created in BioRender. Malvestiti, M. (2026) https://BioRender.com/01fi6fr.

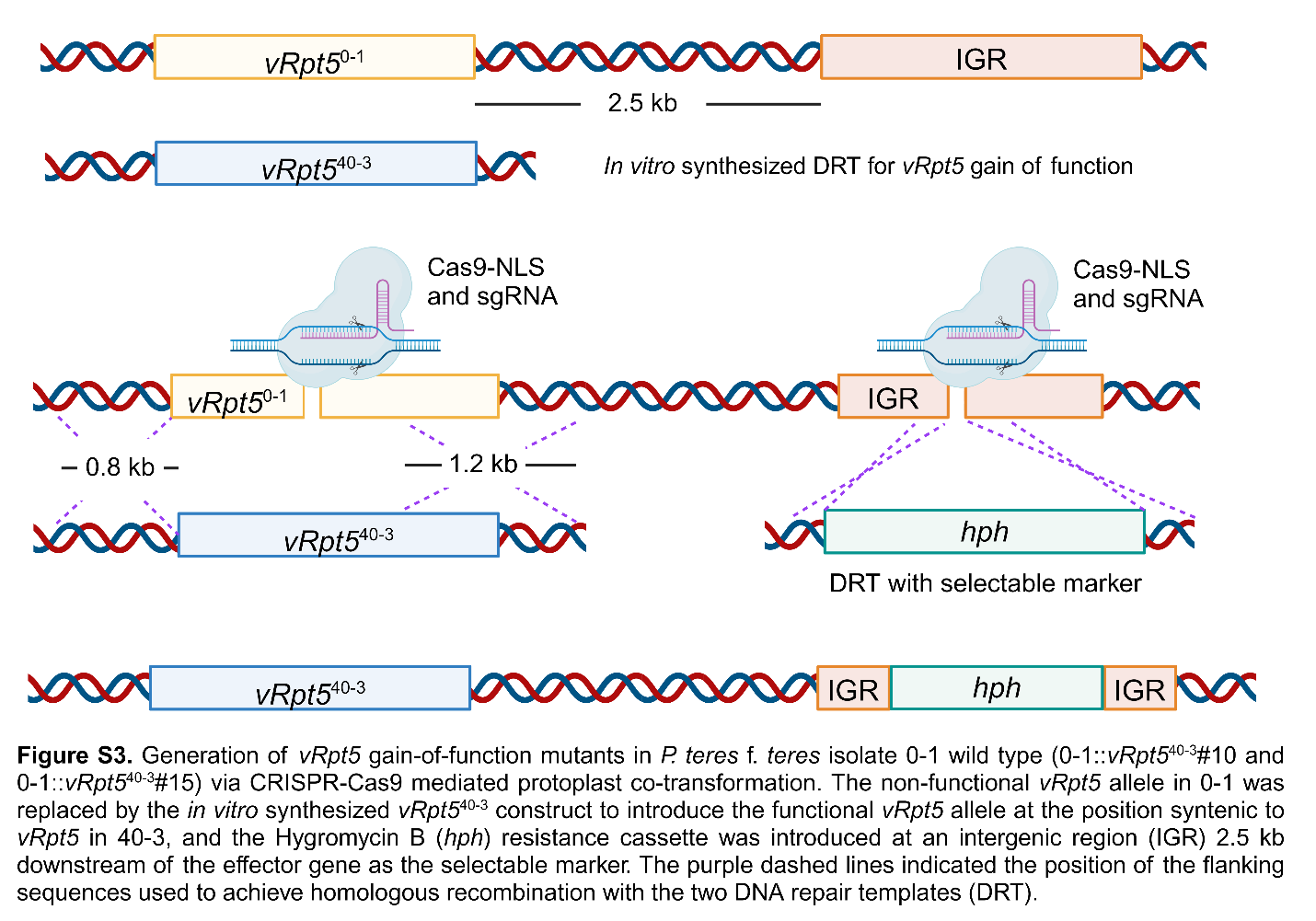

**Fig. S4** Molecular characterization of *vRpt5* locus in *P. teres* f. *teres* isolates 40-3 and 0-1 wild type and mutants. Gel electrophoresis shows the *vRpt5* allele in 40-3 wild type (lane 1), the recombined *vRpt5* allele in the gene disruption mutants including the 1.1 kb *Nat1^R^* resistance cassette (Δ*vRpt5*#2 and Δ*vRpt5*#5; lane 2 and 3), the reintroduced functional *vRpt5*^40-3^ allele in the complementation mutants (Δ*vRpt5*::*vRpt5*^40-3^#1 and Δ*vRpt5*::*vRpt5*^40-3^#6; lane 4 and 5), the wild type non-functional *vRpt5* allele in 0-1 wild type (lane 6), and the functional *vRpt5*^40-3^ introduced in the 0-1 gain-of-function mutants (0-1::*vRpt5*^40-3^#10 and 0-1::*vRpt5*^40-3^#15; lane 7 and 8). DNA amplification of *vRpt5* was obtained for each isolate using the same primers. N = No template control. L = 1 kb ladder. Created in BioRender. Malvestiti, M. (2026) https://BioRender.com/168dp7x

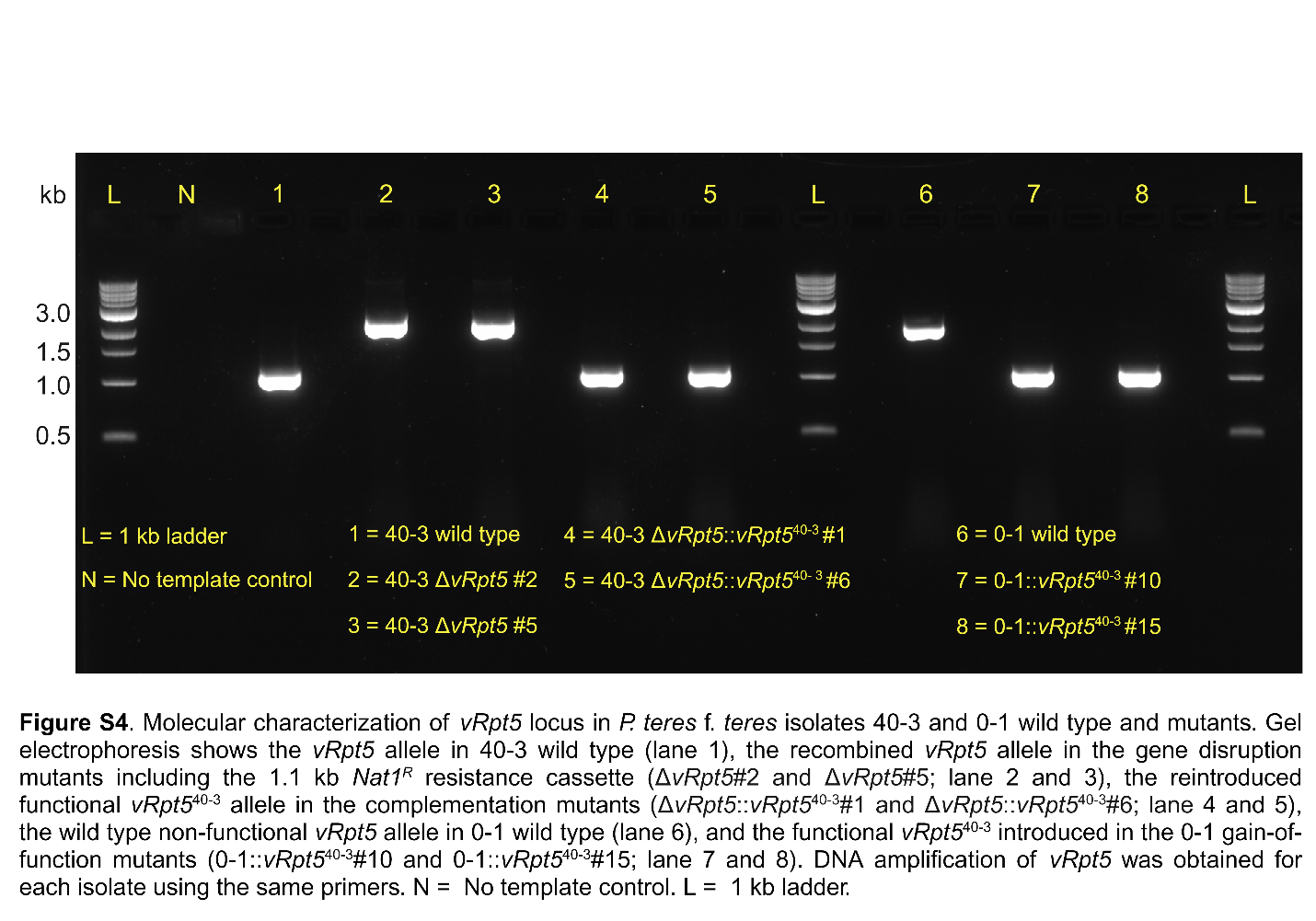

**Fig. S5** Alignment of different *vRpt5* haplotype identified in the global P. *teres* f. *teres* population used in the GWAS. The functional *vRpt5* allele (Haplotype 1) was found only in a subset of isolates originating from Morocco. Created in BioRender. Malvestiti, M. (2026) https://BioRender.com/03c9e5w.

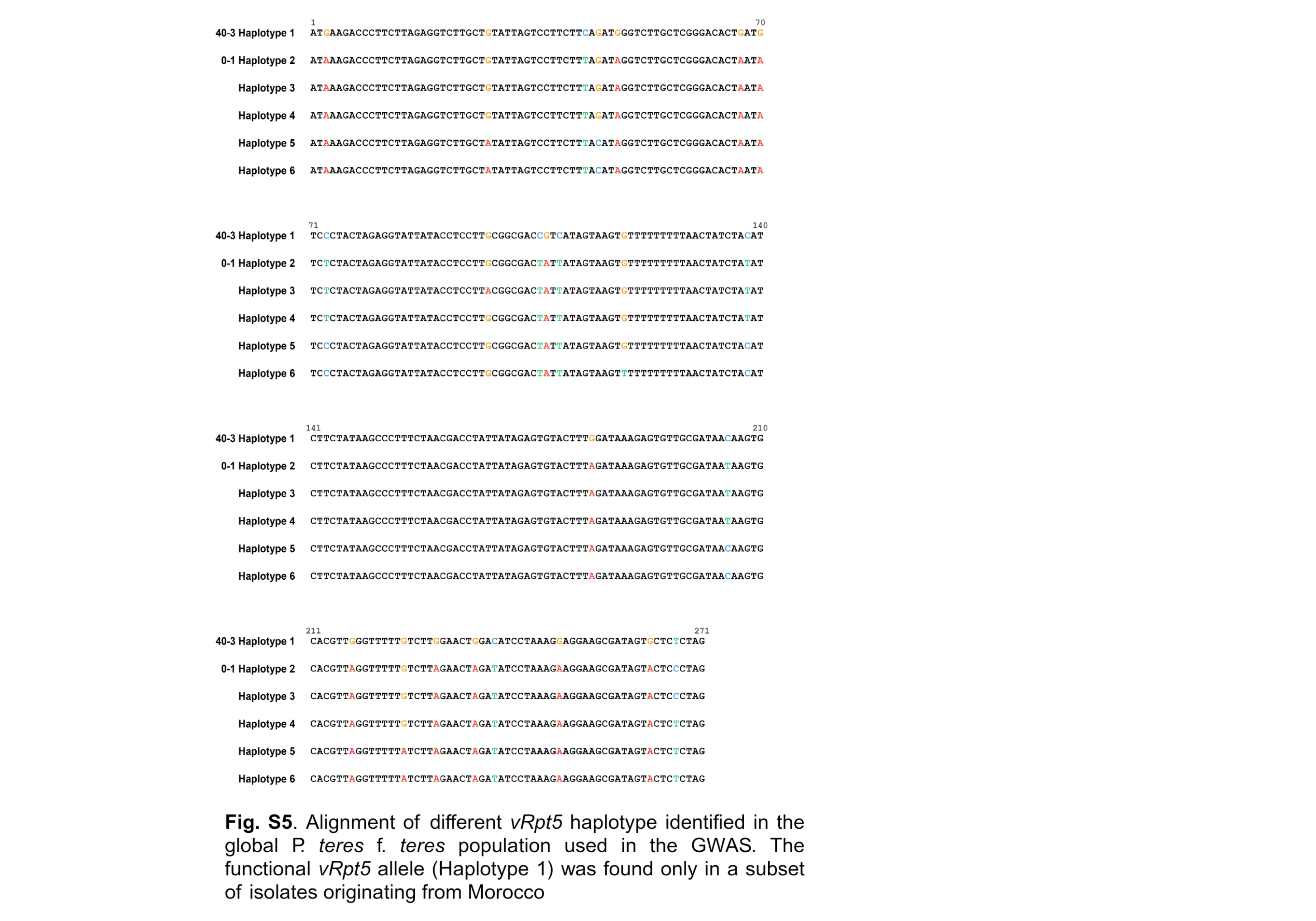

**Fig. S6** NFNB symptoms observed at 7 dpi on secondary leaves of barley line Beecher upon inoculation with (**a**) *P. teres* f. *teres* wild type isolate 40-3, *vRpt5* gene disruption mutants (40-3Δ*vRpt5*#2 and 40-3Δ*vRpt5*#5), and *vRpt5* complementation mutants (40-3Δ*vRpt5*::*vRpt5*^40-3^#1 and 40-3Δ*vRpt5*::*vRpt5*^40-3^#6), and (**b**) with 0-1 wild type, and gain of function mutants (0-1::*vRpt5*^40-3^#10, and 0-1::*vRpt5*^40-3^#15). Two representative leaves inoculated with each respective isolate are shown. (**c** and **d**) Distribution of disease reaction types scored in three independent disease assays for each isolate-barley combination. Groups with different letters differed significantly at an α = 0.05 using one-way ANOVA and Tukey HSD test. Created in BioRender. Malvestiti, M. (2026) https://BioRender.com/usm4rvl.

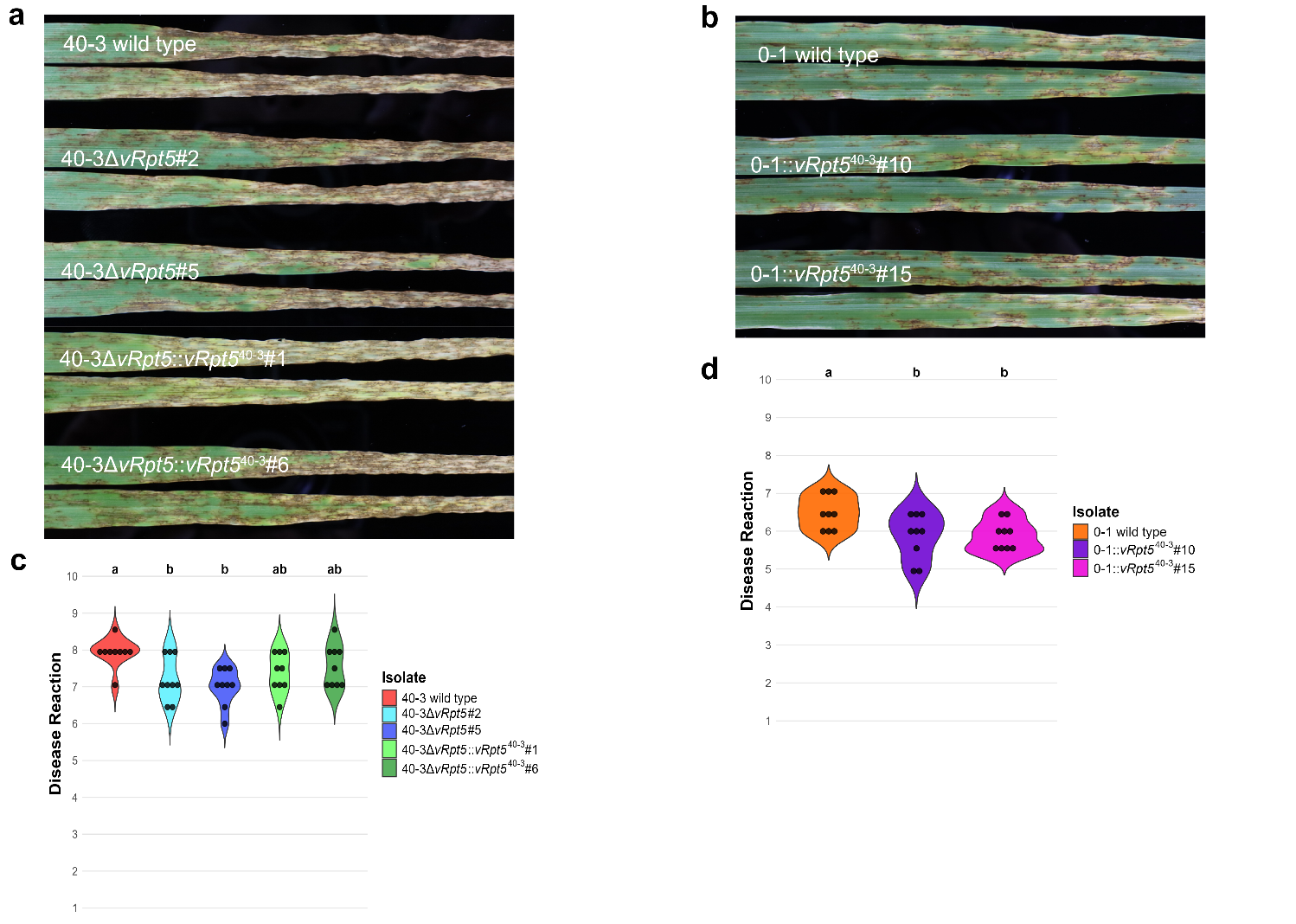

**Fig. S7** *vRpt5* transcribed region identified with RACE and standard nested PCR. (**a**) Annotation of *vRpt5* showing three exons (grey arrows), two introns (white arrows), protein coding region (CDS, yellow arrow), last 5’ and 3’ RNAseq reads (orange bars), 5’ UTR (violet bar) and 3’ UTR (green bars). Dark blue arrows indicate position and number of primers used to perform RACE and standard nested PCR. The light blue box at the 3’ end of the transcript indicates the position of the 3’ adapter ligating at the polyA tail of the *vRpt5* transcript used to performed 3’ RACR-PCR. (**b**) Gel electrophoresis showing amplicons obtained from gDNA and cDNA sample at the 5’ UTR end of *vRpt5* using tandem primers (3, 4 and 5) pairing with the *vRpt5* specific primers 2 (inner nested PCR) and 1 (outer nested PCR). (**c**) Gel electrophoresis showing amplicons obtained from cDNA sample using RACE-PCR at the 3’ UTR end of *vRpt5* using outer (6, 3’ outer) and inner (7, 3’ inner) primers pairing with a primer aligning at the 3’ adapter sequence. N = No template control. L = 0.1 kb ladder. Created in BioRender. Malvestiti, M. (2026) https://BioRender.com/77x8hs7.

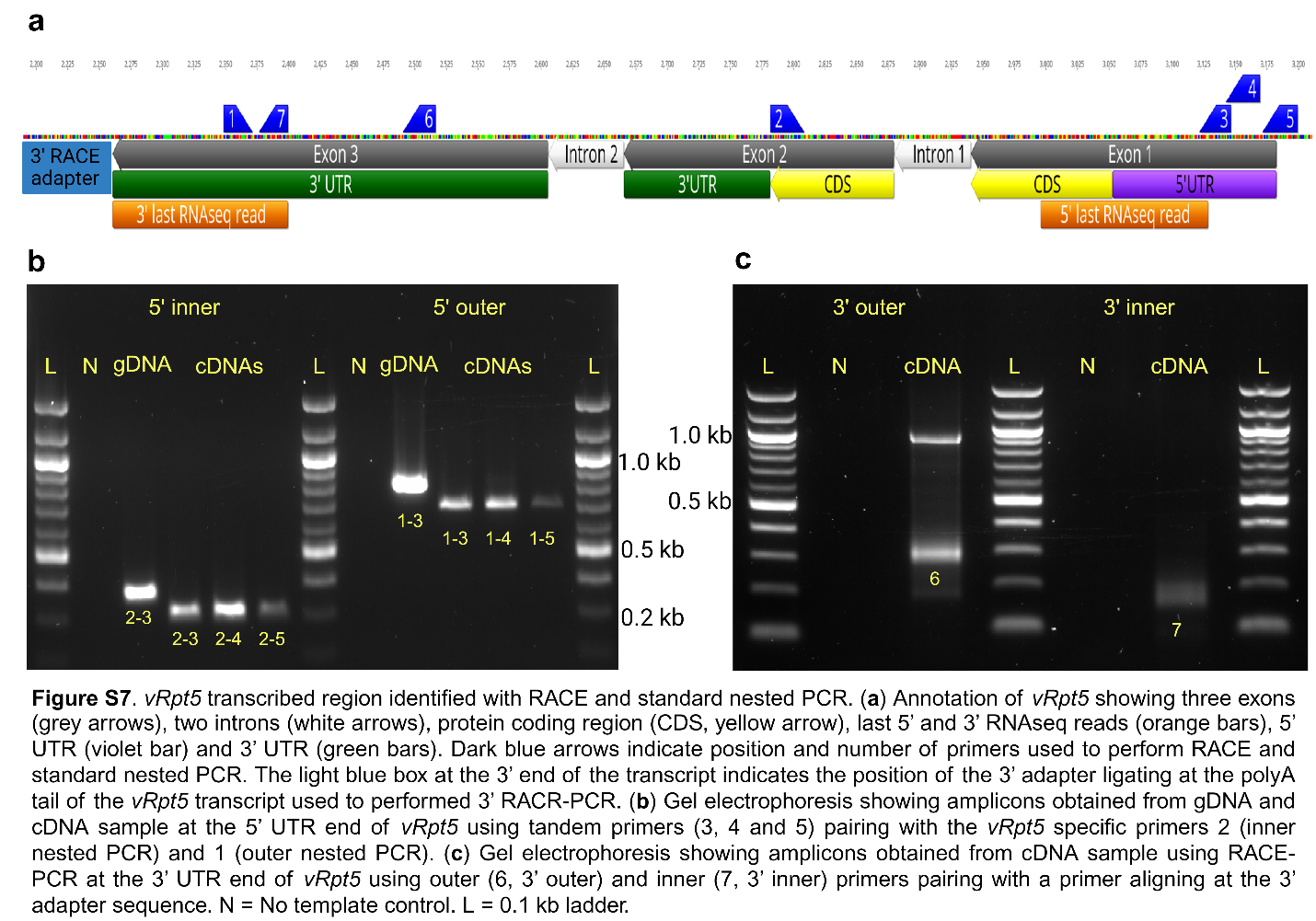

**Fig. S8** *Actin* and *vRpt5* transcript detected at 96 hpi in leaves of barley line Beecher inoculated with *P. teres* f. *teres* isolate 40-3 and 0-1 wild type and mutants. Gel electrophoresis showing amplicons of *P. teres* f. *teres* gene *actin* (**a**) and *vRpt5* (**b**) obtained from gDNA (left band) and cDNA (right band) samples of 40-3 wild type (lane 1), 40-3Δ*vRpt5*#2 (lane 2) and 40-3Δ*vRpt5*#5 (lane 3), 40-3Δ*vRpt5*::*vRpt5*^40-3^#1 (lane 4) and 40-3Δ*vRpt5*::*vRpt5*^40-3^#6 (lane 5), 0-1 wild type (lane 6), and 0-1::*vRpt5*^40-3^ #10 (lane 7) and 0-1::*vRpt5*^40-3^ #15 (8). The two amplicons of each isolates are separated by an empty lane. Both *Actin* and *vRpt5* amplifications were designed to target a gene region that included an intron to distinguish gDNA from cDNA based on band size. 40-3Δ*vRpt5*#2 and 40-3Δ*vRpt5*#5 and 0-1 wild type showed no *vRpt5* expression because of *vRpt5* gene disruption and presence of a non-functional allele, respectively. N = No template control. L_1_ = 1 kb ladder. L_2_ = 0.1 kb ladder. Created in BioRender. Malvestiti, M. (2026) https://BioRender.com/7ms4xy0.

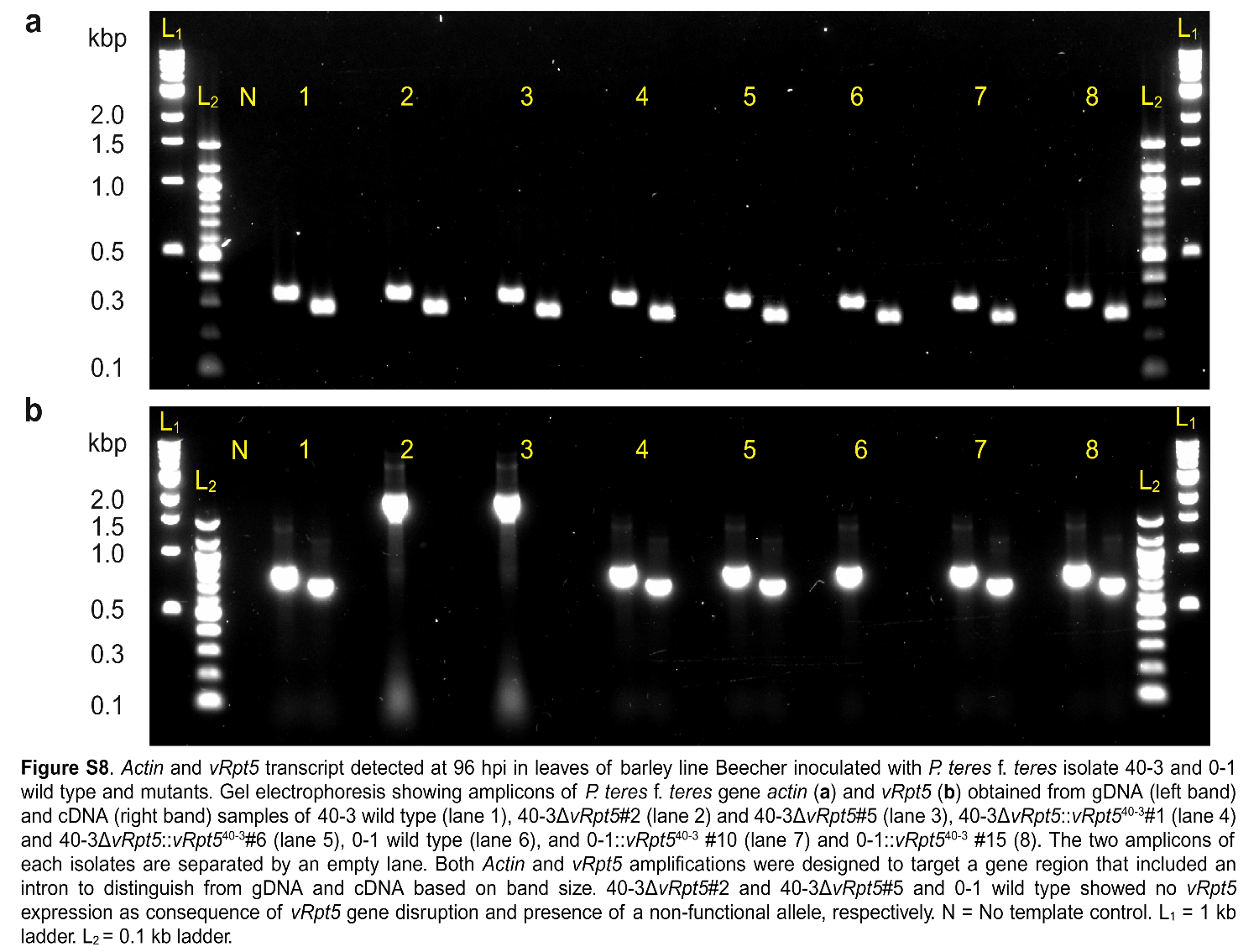

**Fig. S9** Mature vRpt5 peptide model generated with AlphaFold3 and confidence score. Created in BioRender. Malvestiti, M. (2026) https://BioRender.com/gi31pc4.

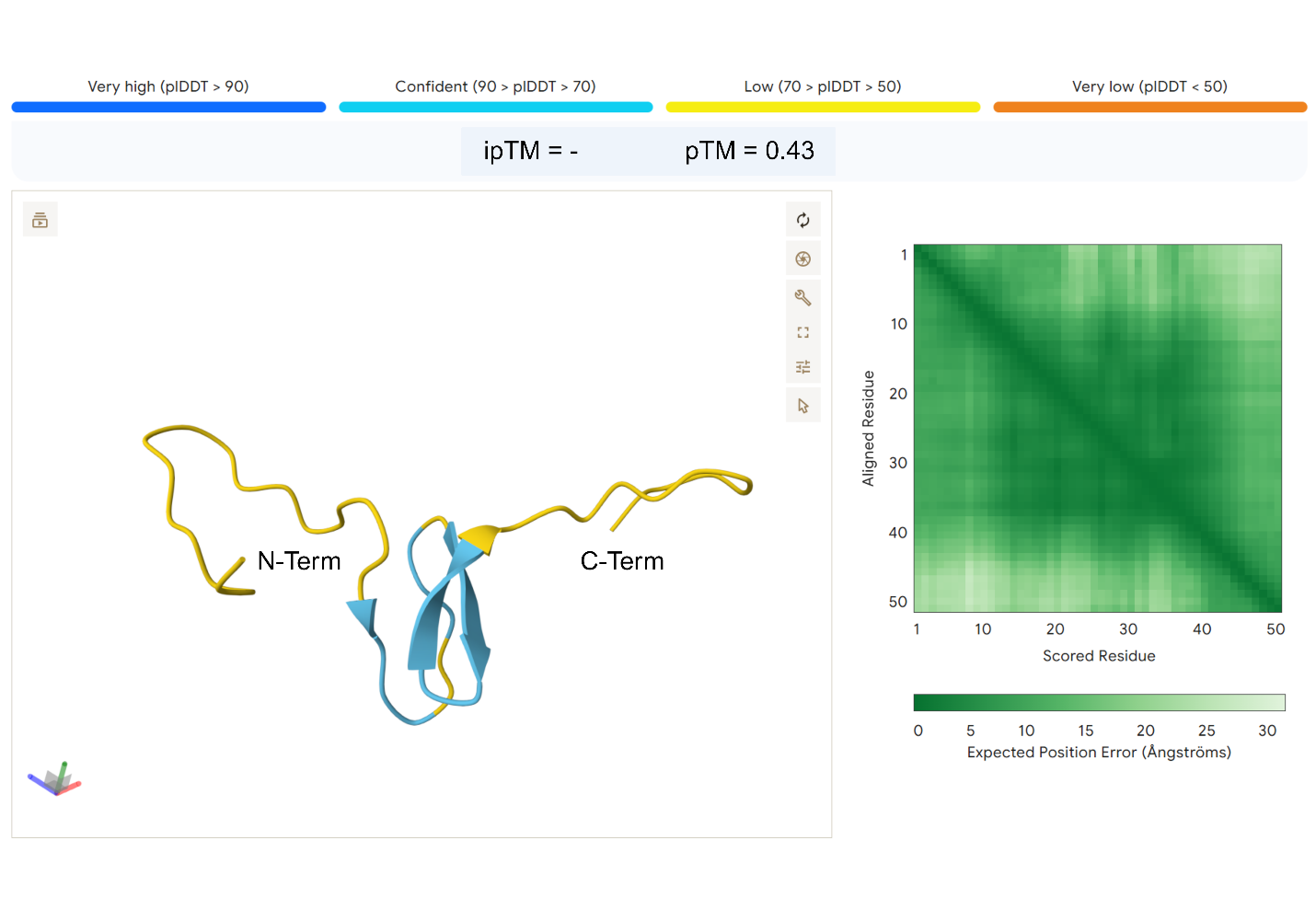

**Fig. S10** Heterologous expression, purification and infiltration assay of mature vRpt5. (**a**) SDS page showing purified vRpt5 peptide from *Pichia* Culture Filtrate (CF). vRpt5 used in infiltration assays is visible as a stained band at ~5 KDa (lane 1). The CF sample obtained from *Pichia* transformed with the empty expression vector (pGAPZα-A) did not contain an enriched protein band at ~5 KDa (CF-Empty, lane 2). vRpt5 was purified via cation exchange from *Pichia* CF-vRpt5 (lane 3). FT = flow through (lane 4); W = unbound wash (lane 5); F3 to F8 refer to eluted fractions with a buffer-salt gradient (lane 6 to lane 11). vRpt5 is present in F4, F5, F6 and F7. L = Precision Plus Protein Dual Xtra Protein Ladder (Bio-Rad). (**b** and **c**) Leaf response observed upon mock infiltration (MES 10 mM, pH = 5.5) and partially purified vRpt5 (10 ng μL^-1^) in barley lines Heartland (**b**) and CI5791 (**c**). Infiltrated area is marked by two black arrows. Leaf response was evaluated at 5 days post infiltration and imaged using the chlorophyll autofluorescence method (Landeo Villanueva et al. 2021). Created in BioRender. Malvestiti, M. (2026) https://BioRender.com/e575a9l.

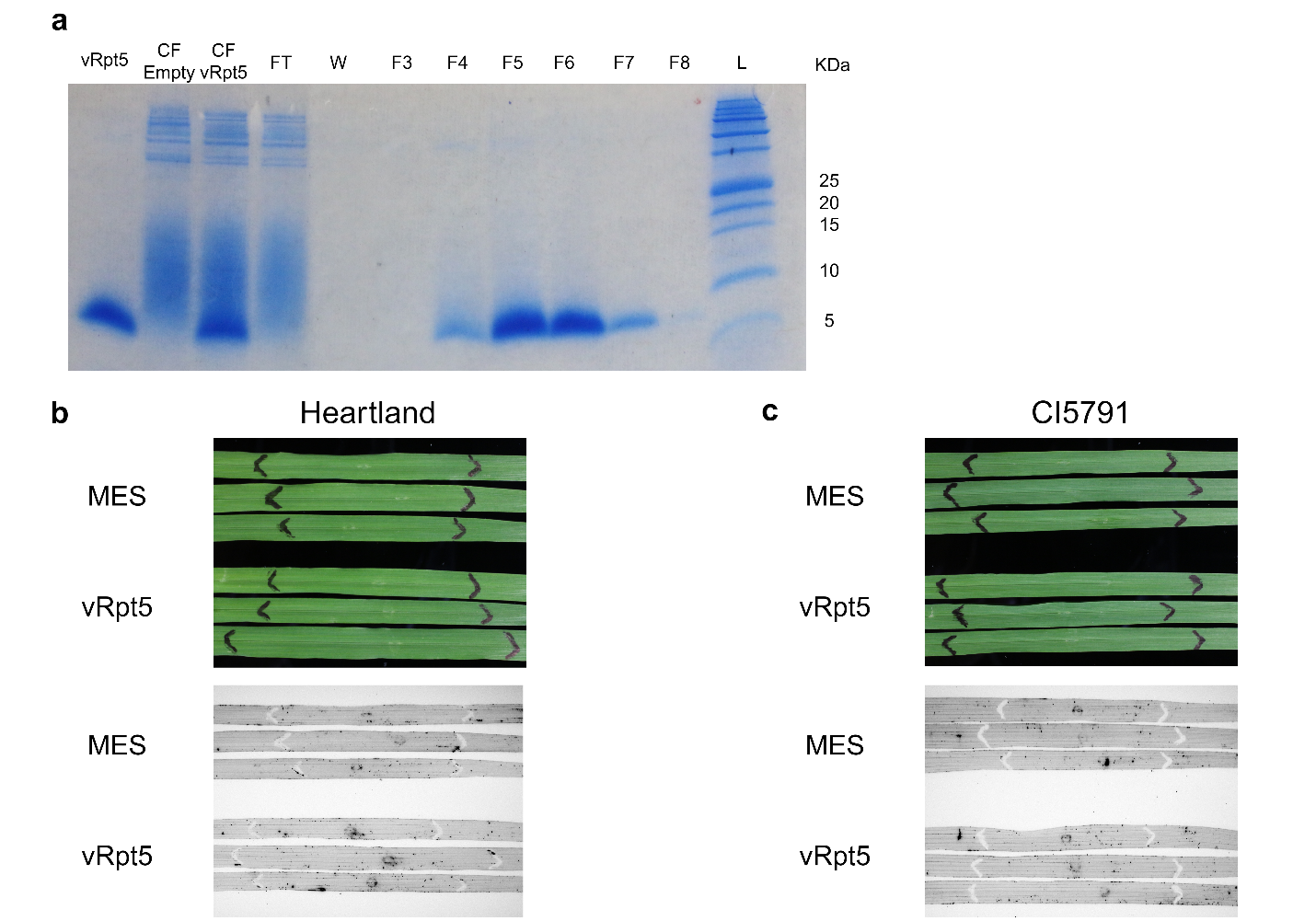

**Table S1** GWAS genotypic data: markers used in the GWAS to identify significant association with virulence on barley line CI5791 mapping to a given position in the genome of P. teres f. teres isolate 40-3. Bonferroni threshold (-log10 (P)) for significant association = 6.0023. GWAS phenotypic data: average disease reaction type scoring upon inoculation of a global P. teres f. teres isolate population on CI5791 and corresponding vRpt5 haplotype. NA indicated vRpt5 coverage < 50%.

**Table S2** Primer sequences used in this study. Underlined base pairs indicate target specific sequences. Base pairs in italics indicate overhanging flanks for homologous recombination.

**Table S3** Disease reaction types of parental barley lines CI5791, Heartland, ND Genesis, CI9819 and Beecher and on the parental and progeny lines of the barley RIL population CI5791 × Tifang upon inoculation with P. teres f. teres isolates 40-3 wild type and mutants and 0-1 wild type and mutants. SD = Standard deviation.

**Table S4** Disease reaction types of parental barley lines CI5791, Heartland, ND Genesis, CI9819 and Beecher and on the parental and progeny lines of the barley RIL population CI5791 × Tifang upon inoculation with P. teres f. teres isolates 40-3 wild type and mutants and 0-1 wild type and mutants. SD = Standard deviation.

**Table S5** vRpt5 relative expression and statistical analysis. For each biological replicate (R1, R2 and R3) relative expression levels have been calculated as 2-∆∆Cq using actin as housekeeping gene for normalization. Mean Cq refers to team mean calculated among the four technical replicates for each time point. SEM = Standard error of the mean.

**Table S6** RIP mutation data analysis in P. teres f. teres isolates 0-1 and 40-3.

**Method S1** P. teres f. teres cultivation, inoculum preparation and disease assays on barley.

Fungi were grown for 5 days in darkness at 20 °C on solid medium consisting of ddH_2_O (75% v/v), V8 vegetable juice (25% v/v, The Campbell Company, USA), Potato Dextrose Agar (10 g L-1, Difco, USA), BactoAgar (10 g L^-1^, Criterion, USA) and CaCO3 (3 g L^-1^, ThermoScientific, USA). Conidiogenesis was induced upon 24-h constant exposure to white light (20 °C), followed by 24-h dark incubation (15 °C). Conidia were harvested in sterile ddH_2_O and adjusted to a density of 2000 conidia mL^-1^. Spore clumping was prevented by adding 70 µL of Tween 20 (J.T. Baker Chemical Co.) for each 50 mL of conidial suspension. Barley seedlings (parental and progeny lines) were planted in racks containing 96 conetainers (Stuewe & Sons, Inc.), with barley cultivar “ND-Genesis” planted in the outside border to reduce edge effect. Seedlings were grown in a greenhouse for 14 days, or until secondary leaves were fully expanded. Disease assays on the parental lines CI5791, CI9819, ND-Genesis, Heartland and Beecher were conducted by homogenously spray-inoculating nine seedlings for each parental line with 30 mL of conidial suspension. Disease assays on the CI5791×Tifang (CT) populations were conducted by homogenously spray-inoculating 111 progeny lines, along with the respective parental lines (three seedlings for each line), with 100 mL of conidial suspension. Plants were inoculated using a paint sprayer (DeVilbiss, model# SRIPRO-635G-10, UK). Inoculated plants were placed in mist chambers (100% relative humidity, 21 ℃) under 24-h of light. After 24 h, plants were transferred to growth chambers and incubated under a 12-h light cycle (500 µmol m^-^² s^-1^ photosynthetic photon flux density, 21 ℃). Disease reaction type was scored on secondary leaves at 7 days post-inoculation (dpi) based on a 1 (highly resistant) to 10 (highly susceptible) scale developed by Tekauz (1985). Each isolate was inoculated on each barley population and parental lines in three independent replicates, and the mean of the three replicates was used for further analysis.

*Tekauz A. 1985. A numerical scale to classify reactions of barley to Pyrenophora teres. Canadian Journal of Plant Pathology. 7, 181–183.*

**Method S2** P. teres f. teres isolate 40-3 genome assembly and RNAseq of fungal in-vitro culture.

Reference Genome Assembly

*P. teres* f. *teres* isolate 40-3 PacBio HiFi DNA sequencing reads (Bioproject: PRJNA1515179) were assembled using Hifiasm 0.25.0 (Cheng et al. 2021). QUAST 5.3.0 (Gurevich *et al.*, 2013) was used to assess assembly quality. Merqury 1.3 (Rhie *et al.*, 2020) was used to assess assembly completeness using k-mer analysis. Tidk 0.3.2 (Brown *et al.*, 2025) was used to identify telomeric repeats. Mapping markers developed by Li *et al.* (2024) were aligned to the assembly to determine chromosome numbering and orientation. Misassembled sequences were identified and corrected manually based on coverage and mapping characteristics. Gaps were represented using strings of 100 N’s. The assembly was polished using paired-end Illumina reads (Bioproject: PRJNA1515179) with Pilon 1.24 (Walker *et al.*, 2014) with mindepth=3.

RNAseq of fungal culture

*P. teres* f. *teres* isolate 40-3 was grown in 75 mL YEPD medium consisting of ddH_2_O (100% v/v), Yeast Extract (3 g L^-1^, Thermo Fisher Scientific, PA, USA), Peptone (10 g L^-1^, RPI, IL, USA), Sucrose (10 g L^-1^, Thermo Fisher Scientific, PA, USA) and D-Glucose (10 g L-1, RPI, IL, USA), amended with the histone deacetylase inhibitors trichostatin A (125 nM) or suberoylanilide hydroxamic acid (125 μM) (Meile et al. 2020). After 4 days, cultures were strained through Miracloth (MilliporeSigma) and washed with ddH_2_O. Fungal tissue was then flash frozen in liquid N_2_ and lyophilized overnight. 5 mg dried fungal tissue were ground using a chilled mortar and pestle. Total RNA was extracted using the RNA Clean & Concentrator™-5 kit (Zymo Research). RNA from the three treatments was pooled, and frozen RNA was sent to Novogene, where it was then sequenced using the PacBio Revio platform. Roughly 13 million Iso-Seq Reads were obtained. pbmm2 (https://github.com/PacificBiosciences/pbmm2) was used to align Iso-Seq data to the 40-3 genome assembly. Data is available under Bioproject [PRJNA1515179](https://www.ncbi.nlm.nih.gov/bioproject/PRJNA1515179).

Annotation of candidate effector genes

Paired-end RNA-seq reads from *in-planta* infection timepoints and *in-vitro* fungal cultures were aligned to the 40-3 genome assembly using STAR 2.7.11b (Dobin et al. 2012) with parameters alignIntronMin=5, alignIntronMax=3000, alignMatesGapMax=3000, and outFilterMultimapNmax=100. Mapped reads were assembled into transcripts using Stringtie 3.0.3 (Shinder et al. 2026) with parameters s=1 and m=200. Candidate effector genes were annotated using EffectorGeneP (Sperschneider *et al.*, 2026) using *Parastagonospora nodorum* gene model set and the software’s SIGNALP4 and TMHMM were used to predict signal peptide for secretion and transmembrane domain.

*Brown MR, Gonzalez de La Rosa P, Blaxter M. 2025. Tidk: a toolkit to rapidly identify telomeric repeats from genomic datasets. Bioinformatics 41(2), btaf049*

*Cheng H, Concepcion GT, Feng X, Zhang H, Li H. 2021. Haplotype-resolved de novo assembly using phased assembly graphs with hifiasm. Nature Methods 18:170-175.*

*Dobin A, Davis CA, Schlesinger F, Drenkow J, Zaleski C, Jha S, Batut P, Chaisson M, Gingeras TR. 2013. STAR: ultrafast universal RNA-seq aligner. Bioinformatics. 1;29(1):15-21.*

*Gurevich A, Saveliev V, Vyahhi N, Tesler G. 2013. QUAST: quality assessment tool for genome assemblies. Bioinformatics 15;29(8):1072-5*

*Li J, Wyatt NA, Skiba RM, Kariyawasam GK, Richards JK et al. 2024. Variability in Chromosome 1 of Select Moroccan Pyrenophora teres f. teres Isolates Overcomes a Highly Effective Barley Chromosome 6H Source of Resistance. Mol Plant Microbe Interactions. 37(9):676-687.*

*Meile L, Peter J, Puccetti G, Alassimone J, McDonald BA, Sánchez-Vallet A. 2020. Chromatin dynamics contribute to the spatiotemporal expression pattern of virulence genes in a fungal plant pathogen. mBio 11:e02343-20.*

*Rhie A, Walenz BP, Koren S, Phillippy AM. 2013. Merqury: reference-free quality, completeness, and phasing assessment for genome assemblies. Genome Biology 14;21(1):245.*

*Shinder I, Pertea G, Hu R, Rudnick Z, Pertea M. 2026. StringTie3 improves total RNA-seq assembly by resolving nascent and mature transcripts. Nature Methods 23, 1126–1137.*

*Sperschneider J, Langlands-Perry C, Chen J, Lubega J et al. 2026. EffectorGeneP: accurate gene annotation in pathogen genomes from infection transcriptomes. bioRxiv* [*https://doi.org/10.64898/2026.05.04.722827*](https://doi.org/10.64898/2026.05.04.722827)

*Walker JB, Abeel T, Shea T, Priest M, et al. 2014. Pilon: An Integrated Tool for Comprehensive Microbial Variant Detection and Genome Assembly Improvement. PLoS ONE 9(11): e112963.*

**Method S3** P. teres f. teres protoplast generation and CRSIPR-Cas9-mediated transformation.

To obtain *P. teres* f. *teres* protoplasts, a fungal liquid culture was set up by inoculating 100 mL of autoclaved YEPD liquid medium consisting of ddH_2_O (100% v/v), Yeast Extract (3 g L^-1^, Thermo Fisher Scientific, PA, USA), Peptone (10 g L^-1^, RPI, IL, USA), Sucrose (10 g L^-1^, Thermo Fisher Scientific, PA, USA) and D-Glucose (10 g L^-1^, RPI, IL, USA) contained in an Erlenmeyer glass flask with 5000 fresh harvested *P. teres* f. *teres* conidia and shake incubated (20 °C, 200 rpm) in darkness for 48 hours. 40 mL of the obtained fungal biomass were transferred into two 50 mL Falcon tubes, centrifuged 10 minutes (3500 g, 20 °C) and washed twice with filter sterilized (Corning bottle-top vacuum filter system, 0.2 µm pore size, Merk KGaA, Germany) PBE buffer (pH = 5.8) consisting of ddH_2_O (100% v/v), NaCl (1 M, Thermo Fisher Scientific, PA, USA), MgCl_2_ 6H_2_O (10 mM, Thermo Fisher Scientific, PA, USA), KH_2_PO_4_ (10 mM, Thermo Fisher Scientific, PA, USA).

At the same time, the protoplasting enzyme solution was prepared by adding 0.1 g Yatalase (Takara Bio, USA), 0.1 g Driselase (Merk KGaA, Germany) and 0.1 g β-Glucanase (Merk KGaA, Germany) to 40 mL PBE buffer. Enzyme powders were dissolved by stirring for five minutes and the resulting solution was filter sterilized (Corning bottle-top vacuum filter system, 0.45 µm pore size, Merk KGaA, Germany). The washed fungal biomass was then resuspended in 40 mL protoplasting enzyme solution in a sterile plastic deep-well petridish (100 mm × 25 mm, Merk KGaA, Germany) and shake-incubated (30 °C, 90 rpm) for 8 hours in darkness on a plate shaker. After digestion of fungal cell walls, the protoplast suspension was transferred with a 3 mL plastic pipette from the deep well petri dish into a pre-chilled sterile glass beaker by filtering the suspension through a double layer of miracloth tissue. The protoplast suspension was then transferred into 50 mL Falcon tube, and the glass beaker was rinsed with 5 mL filter sterilized, pre-chilled STC buffer consisting of ddH_2_O (100% v/v), Sorbitol (1.2 M, Merk KGaA, Germany), Tris-HCl (10 mM, pH = 7.5) and CaCl_2_ (10 mM, Merk KGaA, Germany). The volume of the protoplast suspension was adjusted to 40 mL with STC buffer before being counted and centrifuged (5 minutes, 2000 g, 4 °C). Round intact protoplasts were counted on a hemocytometer, and protoplast density was adjusted to 10^8^ protoplasts 100 µL^-1^. For each CRISPR-Cas9 targeted gene edition, one 100 µL aliquot of 10^8^ protoplasts 100 µL^-1^ was transferred into a clean prechilled 15 mL plastic tube and kept on ice until addition of ribonucleoprotein (RNP) complex and DNA repair template (DRT).

After addition of RNP complex and DRT, the protoplast suspension was mixed by tapping and incubated 20 minutes on ice. At this point, 1 mL of completely dissolved Polyethylene-Glycol (PEG) solution (cooled down to 20 °C) consisting of PEG 3350 (0.6 g mL^-1^ STC buffer) was gradually added to the protoplasts and the suspension was thoroughly mixed until no phase separation was visible. The protoplasts were then incubated 20 minutes at 20 °C. Subsequently, 8 mL STC buffer were gradually added to the protoplasts and the suspension was thoroughly mixed until no phase separation was visible. The protoplast suspension was then centrifuged (5 minutes, 1500 g, 20 °C) and the pelleted protoplasts were resuspended in 2 mL of autoclaved Regeneration Medium (RM) consisting of ddH_2_O (100% v/v), Sucrose (1 M, Thermo Fisher Scientific, PA, USA), Yeast Extract (1 g L^-1^, Thermo Fisher Scientific, PA, USA), and Tryptone (1 g L^-1^ Thermo Fisher Scientific, PA, USA), and incubated on a rotator while swirling for 2 h (20 °C, 30 rpm). Afterwards, the protoplast suspension was transferred into a 50 mL falcon containing 40 mL melted RM with agar (BactoAgar, 8 g L^-1^, Criterion, USA), supplied with the corresponding antibiotic for selection (100 µg mL^-1^ Hygromycin B, Thermo Fisher Scientific, PA, USA; 30 µg mL^-1^ Nourseothricin, RPI, IL, USA), poured into two petri dishes and incubated in darkness for four days until fungal colonies emerged.

For CRISPR-Cas9, single guide (sg)RNAs were designed using the “Find CRISPR sites” function in Geneious Prime® v2026.1 (Dotmatics), *in-vitro*-synthesized using the EnGen® sgRNA Synthesis Kit (New England Biolab, USA) and purified using the RNA Clean & Concentrator-25 kit (Zymo Research, Orange, CA, USA). DNA double strand break (DSB) at the target sequence was introduced by means of the RNP complex, consisting of purified Cas9-NLS protein (2 µM, EnGen® Spy Cas9 NLS, New England Biolab, USA), NEBuffer r3.1 (1×, New England Biolab, USA) and 4 µg of target specific sgRNA. Each RNP complex was assembled in a 20 µL volume and incubated 25 minutes at 20 °C before being added to the fungal protoplasts along with the corresponding DRT.

The nourseothricin resistance cassette (*Nat1^R^*) used to generate vRpt5 gene disruption mutants was amplified from pTEL-Nat (Leisen et al. 2020) with 40 bp overhanging flanks for homologous recombination (HR) at the target *vRpt5* sequence. 30 µg of *Nat1^R^* DRT were added to the protoplasts for transformation.

To generate complementation and gain-of-function mutants, the Hygromycin B resistance cassette (*hph*; Liu and Friesen 2012) was amplified from pDAN-Hyg with 40 bp overhanging flanks for HR at the target intergenic sequence. For co-transformation, 100 µg of *vRpt5*^40-3^ DRT (obtained from pUC19::*vRpt5*^40-3^) and 30 µg of *hph* DRT were added to the protoplasts.

**Method S4** Preparation of inoculated barley leaf sections and laser confocal microscopy.

Each 3 cm leaf section was soaked in 96% EtOH (v/v) until all photoactive pigments were dissolved. Once cleared, each leaf section was immersed in 10% KOH (w/v) and incubated at 85 °C for three minutes, then rinsed three times with phosphate buffer saline (PBS, w/v H_2_O: Na_2_HPO_4_ 2.56 g L^-1^, NaCl 8 g L^-1^, KCl 0.2 g L^-1^, 0.2 g KH_2_PO_4_ L^-1^, pH = 7.4). Subsequently, each leaf was submerged in a 15 mL tube containing 4 mL of staining solution consisting of 4 mL PBS, 0.2% total volume Tween20 (J.T. Baker Chemical Co.), 10 μg mL^-1^ wheat germ agglutinin labeled with fluorescein isothiocyanate (WGA-FITC, Sigma Aldrich), and 20 μg mL^-1^ of propidium iodide (PI, Sigma Aldrich). The tubes were covered with aluminum foil and placed in a vacuum desiccator, which was actively depressurized to -100 kPa for 15 minutes using a two-stage rotary vane pump (Edwards 8.4 CDM RV12) and then held at constant pressure for 3 h. After re-pressurization, leaves were mounted on a microscope slide using EcoMount, cured, and stored until confocal image analysis.

Mounted leaves were analyzed using a Zeiss LSM700 laser-scanning confocal microscope (Zeiss, Germany) with objectives and laser channels settings described in Nelson et al. (2024). Six representative images were taken of each isolate and timepoint combination using both the 20× and 40× objectives. Acquired confocal images (.lsm files) were uploaded to Imaris software v.11.0.1 (Oxford Instruments). Detector gain was set for each sample to avoid saturation, so fluorescence intensities were not compared quantitatively between images. Brightness and contrast were adjusted linearly (gamma = 1.00) for each individual image and respective fluorescence channel to optimize structural visibility. Images were captured from the 3D and slice view, and the photos were cropped to 102 × 102 × 46 µm (X × Y × Z) for final use. Images are shown as maximum intensity projections of confocal z stacks.

**Method S5** Heterologous expression and purification of vRpt5 effector protein, and leaf infiltrations.

Physical properties of the mature vRpt5 peptide including molecular mass, isoelectric points and electric charge, were calculated using the web software “Prot pi protein tool” (https://www.protpi.ch, Josuran 2026) and relative hydrophobicity was determined as a Grand Average of Hydropathy (GRAVY) index using the web software “ProtParam” (https://web.expasy.org/protparam, Gasteiger et al. 2005). Phosphorylation and glycosylation sites were predicted using the web software’s “NetPhos-3.1” (https://services.healthtech.dtu.dk/services/NetPhos-3.1/) and “NetNGlyc-1.0” (https://services.healthtech.dtu.dk/services/NetNGlyc-1.0/), respectively.

The custom plasmid pGAPZα-A (Invitrogen Carlsbad, CA, USA) encoding the mature vRpt5 protein from *P. teres* f. *teres* isolate 40-3 was synthesized by GenScript (Piscataway, NJ, USA). The expression construct contained the endogenous yeast α-factor signal peptide for secretion and the native *vRpt5* open reading frame and stop codon. The recombined plasmid was integrated into the genome of the yeast *Pichia pastoris* strain X33 via electroporation following the manufacturer’s instructions (Invitrogen Carlsbad, CA, USA). After yeast transformation eight independent yeast colonies were selected from high stringency plates containing Zeocin (2000 µg × mL^-1^) to test expression and secretion of vRpt5 (data not shown). One of the selected transformed colonies was used for protein expression throughout the study.

For heterologous expression of vRpt5, *Pichia* was inoculated in 1 L Erlenmeyer glass flasks containing 100 mL aqueous buffered dextrose complex medium, which consisted of Yeast Extract (1% w/v, Fisher Bioreagents, Pittsburgh, PA, USA), Peptone (2% w/v, Fisher Bioreagents, Pittsburgh, PA, USA), D-Glucose (2% w/v, Sigma Aldrich, St. Louis, MO, USA), Casein Hydrolysate (1% w/v, Sigma Aldrich, St. Louis, MO, USA), Yeast Nitrogen Base w/o amino acids (1.34 % w/v, Becton, Dickinson and Company, Franklin Lakes, NJ, USA) and Biotin (4 10⁻⁵ % w/v, MP Biomedicals, Solon, OH, USA), buffered with KPO_4_ (10% v/v, 10 mM, pH = 6). The fermentative culture was shake-incubated in darkness (28 °C, 250 rpm). After 96 hours, the culture was filter-sterilized using Durapore PVDF membranes (0.45 µM, MilliporeSigma, Burlington, MA, USA) to obtain a culture filtrate (CF) sample for vRpt5 purification.

30 mL CF were concentrated, diafiltrated and equilibrated twice against 2-(N-morpholino)ethanesulfonic acid × H_2_O (MES, 50 mM, pH = 5.5, RPI Corp., Mount Prospect, IL, USA) using Amicon Ultra Centrifugal Filter units (3 kDa MWCO, MilliporeSigma, Burlington, MA, USA). 5 mL of equilibrated CF sample were used for vRpt5 partial purification (20 °C) via cation exchange using the ÄKTA start chromatography system (GE Healthcare, Uppsala, Sweden) and a 1 mL HiTrap SP XL column (Cytiva, Marlborough, MA, USA), according to the following settings. Flow rate 0.5 mL × min^-1^; manual sample injection via 5 mL SuperLoop; column equilibration and wash with 5 × column volumes MES buffer (50 mM, pH = 5.5); elution with a 0 to 100% gradient of MES- (50 mM, pH = 5.5) NaCl (300 mM) buffer; elution fixed fraction volume 1 mL; volume of elution gradient 10 mL. Two purification runs were performed each with 5 mL CF sample. The resulting ten eluted fractions were collected in 1.5 mL protein low binding tubes (Eppendorf, Hamburg, Germany) and loaded on gel (16.5% Mini-PROTEAN Tris-Tricine Gel, Bio-Rad, Hercules, CA, USA). After gel run (30 min at 30 V followed by 1 h at 100 V), fixation with H_2_O/MeOH/AcOH (75/20/5 v/v/v; 30 minutes, 20 °C, 50 rpm) and three washes with ddH_2_O (each 5 minutes, 20 °C, 50 rpm) on the shaking bench, the gel page was stained overnight with QC Colloidal Coomassie (20 °C, 50 rpm; Bio-Rad), destained with ddH_2_O (1 hour, 20°C, 50 rpm) while shaking, and photographed. Fractions containing the partially purified effector were combined, diafiltrated and separately buffer exchanged twice against MES (10 mM, pH = 5.5) and KPO_4_ (10 mM, pH = 7.5), using Amicon Ultra Centrifugal Filter units (3 kDa MWCO). 3 mL partially purified vRpt5 solutions were recovered after diafiltration. Protein concentration was determined with Qubit Protein Assay Kit (Invitrogen, Eugene, OR, USA) and adjusted to 100 ng × µL^-1^ with MES (10 mM, pH = 5.5) and KPO_4_ (10 mM, pH = 7.5), respectively.

For the infiltration assays, the vRpt5 solution in MES was diluted to a concentration of 10 ng µL^-1^ with MES (10 mM, pH = 5.5) buffer and kept on ice until leaf infiltration. The vRpt5 solution recovered in KPO_4_ (100 ng µL^-1^) was treated with dithiothreitol (DTT, 5 mM, 15 minutes, 60 °C; Thermo Scientific, Waltham, MA, USA) to denature and inactivate vRpt5 by reducing its disulfide bonds. After DTT treatment the sample was diluted 10 × with KPO_4_ (10 mM, pH = 7.5) to prevent oxidation of thiol groups and consequent protein renaturation and kept on ice until infiltration.

To test the activity of partially purified vRpt5 *in planta*, six fully expanded secondary leaves of barley CI5791 and Heartland and Tifang were infiltrated with the vRpt5 solution in MES at a concentration of 10 ng µL^-1^ corresponding to 5 µM vRpt5. As mock infiltration, MES buffer (10 mM, pH = 5.5) without vRpt5 was used. Infiltrated seedlings were incubated in growth chambers for 5 days (see Methods S1 for temperature, humidity and light conditions) and the leaf response was evaluated and imaged using the chlorophyll autofluorescence method with a Chemidoc XRS system (Bio-Rad) (Landeo Villanueva et al. 2021).

Parallelly, vRpt5 activity was tested on barley CI5791 and Heartland seedlings that were pre-inoculated with wild type 0-1 (see Methods S1 for inoculation procedure). At 24 hours post inoculation, the entire lamina of fully expanded secondary leaves was infiltrated with each vRpt5 sample (5 µM protein in MES or in KPO_4_ buffer after DTT reduction) and MES buffer (10 mM, pH = 5.5) with DTT (0.5 mM) as mock infiltration. The infiltration was performed at three different spots on the lamina (proximal, middle and distal). Inoculated seedlings were incubated in growth chamber and evaluated and photographed at 7 dpi as described in Methods S1.

Both types of infiltration assays were performed in three independent experiments.

*Josuran 2026, Prot pi | Protein Tool. Prot pi Bioinformatics Calculator. Retrieved August 20, 2026*

*Gasteiger E, Hoogland C, Gattiker A, Duvaud S, Wilkins MR, Appel RD, Bairoch A. 2005. Protein Identification and Analysis Tools on the Expasy Server. In: Walker JM (ed). The Proteomics Protocols Handbook. Totowa NJ, USA. Humana Press.*

*Landeo Villanueva S, Malvestiti MC, van Ieperen W, Joosten MH, van Kan JAL. 2021. Red light imaging for programmed cell death visualization and quantification in plant–pathogen interactions. Molecular Plant Pathology, 22(3), 361-372.*

**Dataset S1** vRpt5^40-3^ DNA sequence with annotated gene regions.

gDNA (direction forward)

1-60

GCCACCGCCGTTTCCTTCGAGCTTCCCGGGTGGTACTCCAGGTCGCGCAGGTGAAATGGA

61-120

GATCCCAATCTTGGCATCTGAGCCCGTTCGCCCATCTGATAACCCGCAGTCTACTGCCCC

121-180

TATCCCAAGCGACGCTGTTCCAGACCATGGATACGGTGTTGCACCGCCGCGACCACCCAT

181-240

CATGCTCATCTCAGGCCTGGTTCCTCAGAACCCGGGTCAGTATGCCGACACCGAGTACAT

241-300

GGCGTCTCAAGACAATACCCAGAACCTATACTTCGAGTGCAAGGCTTCCGCATGCTCTTA

301-360

TGATTAGGTACCGTCAGCCTACCGCGCGGCTCCTGGCGTCGACGTGTGCATCTGGTGCAA

361-420

CAATCACCTCCCCGCAGACTATTCAACAAGGAAGTTATGGTGCCATGGTGTTGGCAGGGA

421-480

CGGCCATGAGGTATTCAAGAAGGACAAGGGCGAGGAGACCTTCTGCCCAGAGTGTGACAT

481-540

GACGGTCGGTGCGTAGGGAGACGGCATTTGACTGCGACAACAACCACGACGACAACATGA

541-600

GCGGCTTACCGCTCGTCAAGGTTTCACCTTGACCTTCAAGTAGCATGTAGAGTGAATAGA

601-660

CAAGTAGCATTACACCACCGGAGGACCCCAAGTGACCCAGCATGAAATATGAGCTAAAGC

661-720

TGCACCCCCCTTCGGTACCCGTTTACAAACCGACGGACTATTTTTTATTTGCTATAGACT

721-780

TGTGACAAGAGACAATCGTAGTTGAATAGCCCTTATTAGTACCCCTCTTATTTCCTGTCT

781-840

TGTACCACAGCCCTCGGAGTTACAGAATATACATAAACAAGACCCCGAAATGCTGTAAAT

841-900

AACTAGGTTCTTCACTTGTGACACTGCCTCTAGTGCCTCTTCACCATCTTCCAACGTGAC

901-960

AATGCCTTGCCCTAGAACCAGCTCTCCCAAGCTCTGCTGTATCAAGCGCATAGGCATAGC

961-1020

GCGCATCGTCTCAATCCCCTGTGGCACGGCTTCAACGCCGGCCTCAATCTCCTGAAGCTC

1021-1080

CTTTTCTGGCAAAGGCAAAAAGATCAGCCAAACTTTGTCCGCCTGCGAAGTCATCCTAAA

1081-1140

TTACCTCTCGGCCGTCAGCGCACAGTACGAGGCATCGTCGCCGACGAGGAGATTACCGGC

1141-1200

AAAGGAATCCTAACTACGGTGGCTGTTTTATTAGAACTTAAATTTTAATATTACGAGATA

1201-1260

CCCTGGTTCACTAATTTAGCGCTAGTAAGTTACTTTACCGTCCCGGGTCCTCCGGTCTGC

1261-1320

AAGGGTAATTGATTTCTATATAAGTTATTAAGAGCTTCTTTGAATTCGTATTCTATCTAA

1321-1380

GAGCTATAAGCGTCTTTACCTTTGCGCTTCAATCTTCTTTAGTAACCTTTTAAATATATA

1381-1440

CTACTGGAATAATGAAGACCCTTCTTAGAGGTCTTGCTGTATTAGTCCTTCTTCAGATGG

1441-1500

GTCTTGCTCGGGACACTGATGTCCCTACTAGAGGTATTATACCTCCTTGCGGCGACCGTC

1501-1560

ATAGTAAGTGTTTTTTTTTAACTATCTACATCTTCTATAAGCCCTTTCTAACGACCTATT

1561-1620

ATAGAGTGTACTTTGGATAAAGAGTGTTGCGATAACAAGTGCACGTTGGGTTTTTGTCTT

1621-1680

GGAACTGGACATCCTAAAGGAGGAAGCGATAGTGCTCTCTAGTATGGACGCCGCGACATC

1681-1740

GTTGGCAGTCCACAGCCTATACGCCGATGAGACGGCGACGATGAAGGCGGAACACGTGCT

1741-1800

CGCTCAGGCGTACACCGCGGAAGACCTGTATGTCAGAGGTAGGCTTATCCCTAAGAGACT

1801-1860

CATATCTTTGGCGACCAATAGCTAACTATACATCTTAGAGCCTTGCACTAAAGGAGGTGA

1861-1920

TTATTGCATTGGCTAATGCTCCAAAACCAAATATGTTCCGTCTAGCCAACACAGAGCGAT

1921-1980

AAGTCACACCGCTATCGACACTTGTTAAAGGATCTTAGTGGAAATTTACCGTTCGGAAAG

1981-2040

AGGAACTGTTATATTTAGGGTAATTATTTGTTTATTAAGGTTTCGTTGGGGTAGATAGAT

2041-2100

AATTAGGCTGTGCTTTCTGTCAAGTTGAGTCATGGCTAAATCTTTGTCATGGCGCCTACT

2101-2160

ATCGCTACCTAAGGTGTTGGATAGATTATATATTGAAAAAAAGTTGGGTACCAACTGCGT

2161-2220

TTTGCGATTCATTAGAGTTTCTGAAGATGGTAGTGATATCTAGTTTCGCGAAGTATCCTA

2221-2280

AGATCGCCTGCGACTTAATGGCGAGGCTGTTTGAGGTATTCGTGAACGCGGGTACATACA

2281-2340

CTGTACCCATGTACCCATGCGCTCATGTCCACCGGAATCCTGGGCCATGGGTACGTCTCC

2341-2400

TGTCACACCGTGGTAGACGCCGCTGTTGTCGGTTCTATTAGTTGGCCCGTAAAACCGAAC

2401-2460

CAATAAGTCCGGACTCCGGAGTGAACCTTTGTCCCGGACCCGAGGTAAGATATGGATGTA

2461-2520

AGACGATCGGGATCGCGAGTCATATCGTGTTTGTTTTGGCCAAGCTCCCAATGCAAAGCT

2521-2580

ATGTAGTCTGCGTAGTCTATGTAGCCTGCGCAGTATAGGAGTGACGCATACTCTTTCGCT

2581-2640

ACTAGAATCGAAGACGCACTGGATAACAAGACTACAGAGAGCTTTAAGTCTGCGCAAAGA

2641-2700

AAAAATAAGGGGCAGTTATTACGCGTTACTAGCGCTGTAAGATGGCTAGGCTAGCTCGTA

2701-2760

ATTATACTTGGCTTTGGAAGTCACGTCTTACTGCGGTGTAATCTCGGTCTACGACAAGAC

2761-2820

TTGCCGCGCGTCTCACATCTAAGATAATGCCTTTGAGACTATTAGTAGTCCCGGCGGAAT

2821-2880

CCGCGAGCTCTGATTATTGAATTAGCTAGGGAGTATTCGTGGAGGAGGCGGCGGAGCCTC

2881-2940

CGTGCGCACTTGCCTAAGTACGCTTGGGAAGGCCGATCTTTCCGAAACGGGTAGATATAG

2941-2976

AAGTTAGCACACTACTTACTATAATCGCTCTAGATT

vRpt5 region annotation table view

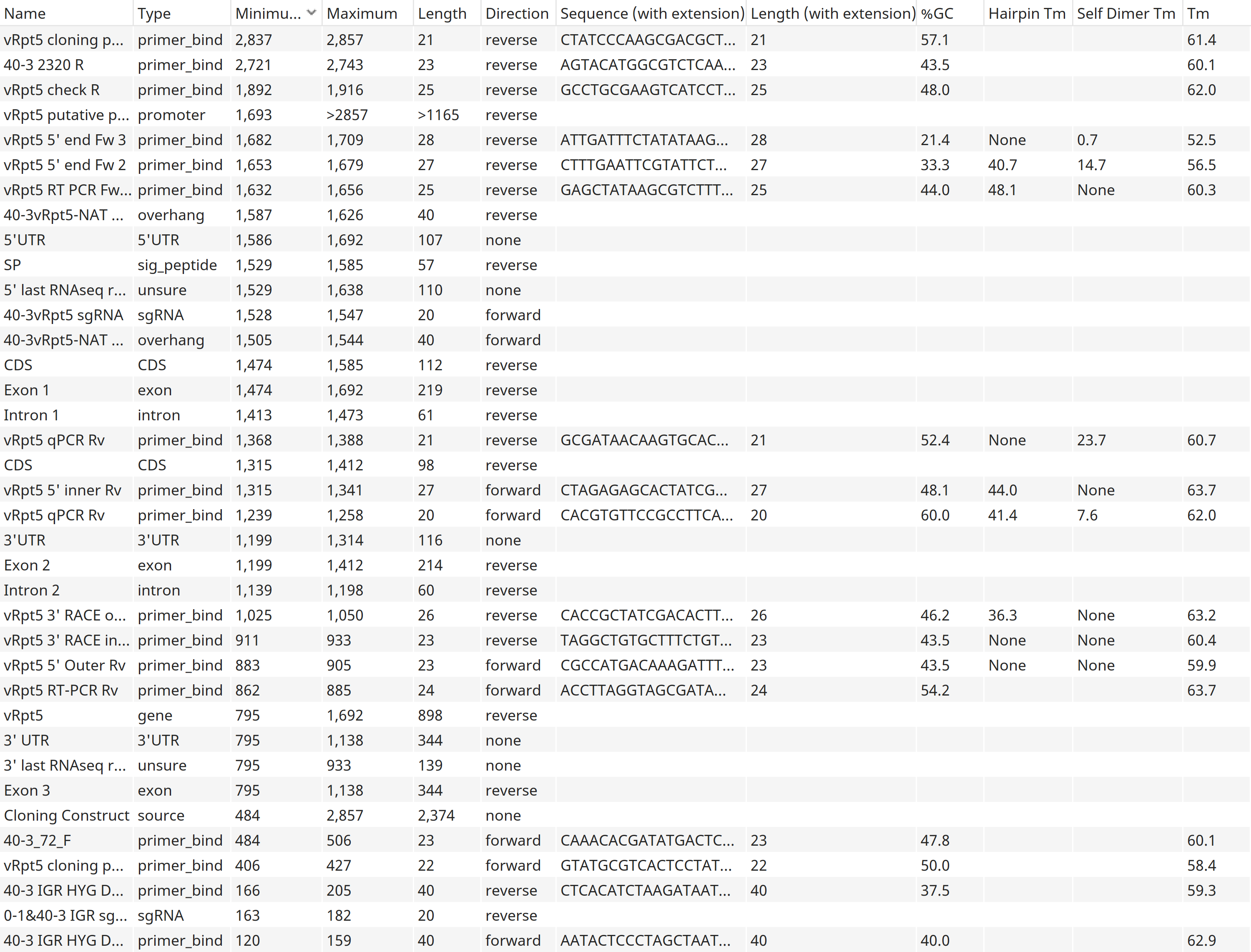

vRpt5 region annotation graphical view

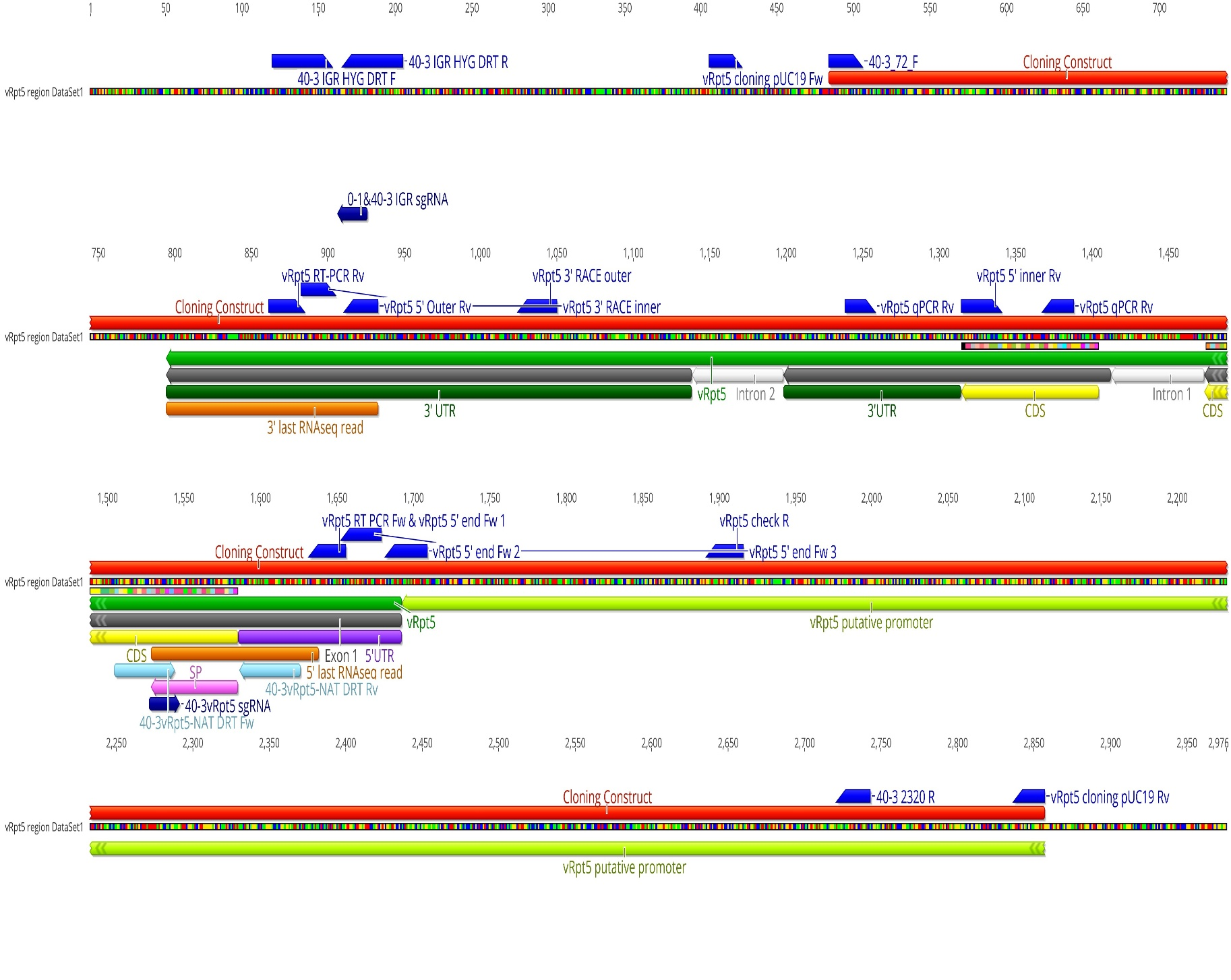
